# The C-tail governs isoform-specific local and global conformational dynamics of non-visual arrestins in aqueous and membrane environments

**DOI:** 10.64898/2026.11.26.769515

**Authors:** Zeynep Nur Cinviz, Oktay Vosoughi, Bariş E. Süzek, Nurcan Tuncbag, Giulia Morra, Ozge Sensoy

## Abstract

Non-visual arrestins, β-arrestin 1 (β-arr1) and β-arrestin 2 (β-arr2), regulate GPCR desensitization, internalization, and signaling, making them potentially attractive therapeutic targets in several diseases. However, their high sequence similarity complicates isoform-specific targeting. Their C-tails exhibit considerably lower sequence conservation, but they remain poorly characterized due to their disordered nature, limiting our understanding of how C-tail conformational dynamics influence arrestin structure and function. To address this gap, we investigated how C-tail dynamics shape conformational landscape of non-visual arrestins and their membrane interactions using millisecond-scale coarse-grained molecular dynamics simulations.

Our findings reveal isoform-specific contributions of the arrestin core and C-tail to activation-related motifs, interdomain rotation, and intramolecular communication networks. Notably, C-tail-swapped constructs largely recapitulated the conformational behavior associated with the corresponding C-tail isoform, highlighting the transferable nature of C-tail-encoded dynamic properties. The isoforms also displayed distinct membrane-binding modes: β-arr1 preferentially engaged the membrane through C-domain, whereas β-arr2 used N-domain. C-tail truncation further altered membrane-binding mode of β-arr1, underscoring the regulatory role of the distal tail in membrane engagement.

In addition to wild-type proteins, we examined the effects of disease-associated mutations on the C-tail dynamics. β-arr1^T224N^ and β-arr2^T268I^ mutants, reported to co-occur in a lung cancer patient sample in the COSMIC database, induced distinct conformational profiles where the former displayed inactive-like whereas the latter favored active-like dynamics.

Overall, our findings highlight C-tail dynamics as a key determinant of isoform-specific arrestin regulation and suggest that disease-associated mutations may reshape arrestin conformational landscapes, potentially affecting their function. These insights may guide the development of isoform- and mutation-specific therapeutic strategies.

## Introduction

Arrestins are multifunctional adaptor proteins that regulate downstream signaling outputs of G protein-coupled receptors (GPCRs) [5,6,7] [1,2], desensitization [6], and trafficking [7]. Among the four mammalian arrestin isoforms, β-arr1 and β-arr2 are the ubiquitously expressed non-visual arrestins, which are responsible for recognizing hundreds of activated GPCRs and orchestrating receptor internalization as well as G-protein-independent signaling pathways. Because of their broad receptor repertoire, non-visual arrestins display remarkable structural plasticity, which enables them to adapt to diverse receptor phosphorylation patterns [8,9,10,11], membrane environments [12,13,14,15,16], and signaling contexts. This conformational versatility has emerged as a central determinant of arrestin function and signaling bias.

In the basal form, arrestins are stabilized by an extensive network of intramolecular interactions, including the polar core and the C-tail that are anchored to the N-domain. Receptor phosphorylation and engagement trigger the release of the autoinhibitory C-tail, followed by relative rotation between the N- and C-domains and extensive rearrangements of key structural motifs such as the finger loop, gate loop, middle loop and membrane-facing C-edge (Figure 1). Cryo-EM structures of GPCR–arrestin complexes have further demonstrated that arrestins can adopt multiple receptor-bound arrangements[17,18,19,20,21] ranging from tail-engaged states to fully core-engaged complexes, with substantial rotations of the arrestin scaffold relative to the receptor. These observations indicate that large-scale domain motions represent a fundamental component of arrestin activation and receptor recognition.

**Figure 1.**
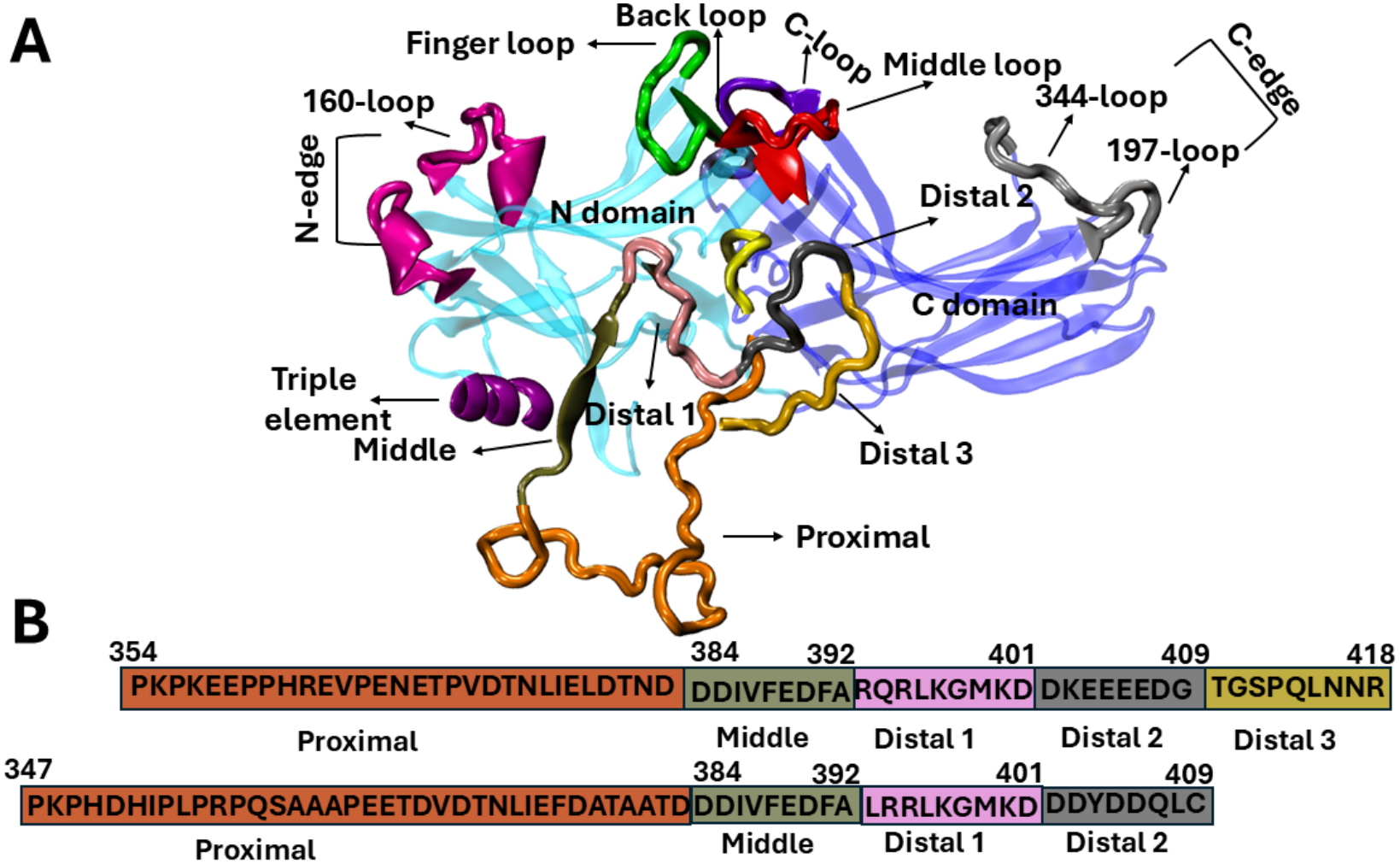
Structural organization of arrestin and sequence mapping of C-tail in β-arr1 and β-arr2. **(A)** Structural representation of arrestin highlighting major functional regions. The N-domain (cyan) and C-domain (blue) are shown along with key structural elements involved in receptor interaction and activation. These include the finger loop, middle loop, back loop, C-loop, and multiple surface-exposed regions such as the N-edge and C-edge. Additional elements such as the 160-loop, 197-loop, and 344-loop are indicated. The C-tail is subdivided into proximal and distal segments (distal 1–3), illustrating its spatial orientation relative to the core domains. **(B)** Sequence-based representation of the C-tail regions of β-arr2 (top) and β-arr1 (bottom). The proximal, middle, and distal segments are annotated along the sequence with residue numbering. β-arr2 C-tail spans residues 347–409, comprising proximal, middle, distal 1, and distal 2 regions. β-arr1 C-tail (residues 354–418) contains an additional distal segment (distal 3), reflecting its longer C-terminal extension.

The long unstructured C-tail of arrestin is emerging as a modulating parameter affecting the structural plasticity of arrestin isoforms and their membrane interactions. The C-tail has been thought to modulate the equilibrium between basal and various active conformations, which may influence the interdomain rotation angle and presentation of membrane-binding interfaces to the lipid bilayer. Indeed, recently, Zhai et.al[22] showed that distinct C-tail dynamics dictate the formation of GPCR-tail and core-engaged complexes between β-arrestin isoforms, highlighting the importance of understanding C-tail dynamics at atomistic level Madhu and Murarka investigated the conformational dynamics of V2Rpp-bound β-arrestin-1 (β-arr1) and β-arrestin-2 (β-arr2) in an aqueous environment by combining machine-learning approaches with atomistic molecular dynamics (MD) trajectories. However, the full C-tails of the arrestins were not included in their study [23]. In a separate study, the conformational dynamics of basal and active β-arr1, including its full C-tail, were investigated in an aqueous environment using temperature replica-exchange molecular dynamics (T-REMD) simulations [24]. Despite these recent advances, the molecular mechanisms underlying the conformational dynamics of C-tail, and its allosteric control over activation-related motifs, interdomain rotation angle and membrane adsorption preferences remain incompletely understood. This is largely due to the disordered nature of the C-tail, which has precluded its resolution in available crystal structures of arrestin. Structural modelling and molecular dynamics (MD) simulations provide a powerful framework to investigate these coupled phenomena at spatial and temporal resolutions inaccessible to most experimental techniques, and specifically coarse-grained MD approaches enable the exploration of long-timescale conformational fluctuations that are essential for understanding arrestin function.

In addition to the intrinsic C-tail-induced modulation, membrane lipids are also important environmental factors that regulate the conformational dynamics and functions of non-visual arrestins. Among these lipids, phosphoinositides, particularly phosphatidylinositol 4,5-bisphosphate [PI(4,5)P₂], have emerged as important modulators of arrestin-membrane interactions and been shown to directly modulate arrestin recruitment and complex stability. Janetzko et al.[25] demonstrated that membrane phosphoinositides act as allosteric regulators of arrestin, stabilizing active conformations and promoting fully engaged GPCR–arrestin complexes. Their work established that phosphoinositide recognition contributes to the transition between transient and stable arrestin-receptor assemblies and provides spatial control over arrestin signaling at the plasma membrane. Furthermore, soluble phosphoinositides alone are capable of modulating conformational changes in arrestins, indicating that lipid interactions can reshape arrestin energy landscapes independently of receptor engagement[26]. Molecular dynamics simulations combined with spectroscopy have revealed that β-arr1 spontaneously associates with lipid bilayers through its membrane-facing C-edge and that PI(4,5)P₂ significantly enhances this interaction [27]. Moreover, biophysical analyses comparing β-arr1 and β-arr2 have shown that the two isoforms exploit distinct structural determinants for lipid engagement. In the basal state, β-arr1 preferentially binds PI(4,5)P₂-rich membranes through its C-edge with relatively higher affinity, whereas β-arr2 exhibits weaker and less selective membrane interactions[12]. These findings suggest that membrane recognition and large-scale arrestin rearrangements are tightly coupled processes, with lipid-dependent stabilization of distinct structural states potentially contributing to receptor-specific signaling outcomes.

Recent studies have linked disease-associated mutations in non-visual arrestins to a range of pathological conditions, including adenocarcinoma, lung cancer, autism, and neurological disorders [28], thereby drawing attention to these proteins as potential therapeutic targets for modulating GPCR signaling. Among these conditions, lung cancer is particularly noteworthy because the two isoforms have been reported to exert opposing effects on disease progression. While β-arr1 has been implicated in promoting tumor development, β-arr2 has been associated with tumor-suppressive effects [29,30]. Nevertheless, only two molecules have been reported to selectively target these isoforms to date [31], highlighting the limited progress in developing isoform-specific therapeutic strategies. This limitation underscores the need to better understand the conformational dynamics of both isoforms in aqueous and membrane environments, between which arrestins shuttle between as part of their functional cycle.

In this work, we employ extensive coarse-grained MD simulations to investigate the interplay between the C-tail dynamics, interdomain rotation and allosteric communication, membrane adsorption behavior, examining how these processes collectively shape isoform-specific properties. We demonstrate that the two wild type arrestin isoforms exhibit distinct conformational dynamics both in solution and at the membrane, which are modulated by their C-tails. Importantly, the differences observed between the two isoforms are found to be transferable upon swapping their C-tails, demonstrating that C-tail-encoded properties contribute substantially to isoform-specific arrestin dynamics. We also investigated how disease-associated mutations affect the global and C-tail conformational dynamics of non-visual arrestins. Given the reported opposing roles of β-arrestin-1 and β-arrestin-2 in lung cancer progression, we sought to determine whether this functional contrast is also reflected in their conformational dynamics when both isoform-specific mutations occur in the same disease context. To this end, we examined β-arrestin-1 T224N (β-arr1 T224N) and β-arrestin-2 T268I (β-arr2 T268I), two mutations reported in the same lung cancer patient sample in the COSMIC database [26]. Both mutants exhibited C-tail dynamics distinct from those of their respective wild-type counterparts. Notably, β-arr1 T224N displayed inactive-like conformational characteristics, whereas β-arr2 T268I exhibited active-like conformational features.

## Methods

### System Modeling and Preparation

The crystal structures of human β-arr1 and β-arr2 used in this study are not available in the PDB[32]. For human β-arr1, the crystal structure of bovine basal arrestin (PDB ID: 1G4M)[33] was used as the template, which shares 100% sequence similarity with human β-arr1. In the template crystal structure, residues G332–S341 located at the C-edge within the 344-loop are missing. Furthermore, residues D385–R393, corresponding to the middle segment of the C-tail, are resolved in the crystal structure. For human β-arr2, the crystal structure of bovine basal arrestin (PDB ID: 3P2D)[34] was used as the template, which shares 96.2% sequence similarity with human β-arr2. In the template, the first 5 residues are missing, while D385-R393 of C-tail is present. The three-dimensional structure of human β-arr1 and β-arr2 were generated by homology modelling using Modeller software[35]. Herein, attention was paid to modelling the C-tail region. For the proximal, distal 1, distal 2, and distal 3 segments (see Figure 1B), the conformation in which these segments were positioned away from the protein core was selected as the initial structure to minimize the risk of conformational trapping on the protein surface.

Basal βarr2- and βarr1-swap systems were obtained by inserting residues P354-R418 of basal βarr1 into basal βarr2, whereas residues P347-G409 of basal βarr2 were inserted into basal βarr1, respectively, using the Modeller software[35]. Basal βarr1 was truncated using VMD[36] after residue G409 (M1-G409), and basal βarr2 was truncated after residue P347 and P354 to build up (M1-P347) and (M1-P354), respectively. Mutant systems were created by converting residue T224 to N224 in basal βarr1 and residue T268 to I268 in basal βarr2 using Maestro Schrödinger[37].

The resulting atomistic models were converted to Martini2[38] using the martinize.py script. The parameters used were based on the parameters suggested by Periole et al.[39] for systems where maintaining protein flexibility and interdomain movement is crucial: a force constant of 500 kJ mol⁻¹ nm⁻², an upper cutoff of 0.9 nm, and lower and upper sequence separation values of 3 and 6, respectively were used. Before starting the simulation, the “rubber bands” located in the “C-tail” and “finger loop” were removed from to maximize flexibility in these regions. The membrane, water box, and ions were added using the insane.py script[40]. The membrane components were adjusted to match the physiological conditions, with 5%PIP2 (Phosphatidylinositol 4,5-bisphosphate), 30%CHOL (Cholesterol), and 65%DPSM (N-stearoyl-D-erythro-sphingomyelin) in each lipid layer. The coarse-grained PIP2 parameters used were applied according to those specified in Sun et.al[41]. Basal βarr1 and βarr2 structures were positioned 6Å away from the membrane. The salt concentration was set to 0.15M using Na^+^ and Cl^-^ ions.

**Table 1:** Overview of the systems, simulation times and replicates investigated in the study.

| **System** | **Environment** | **Box Size** | **Total simulation time** |
|---|---|---|---|
| Basal βarr1 (M1-R418) | Water | 140Åx150Åx145Å | 25 µs x 5 |
|  | Membrane | 140Åx150Åx145Å | 25 µs x 5 |
| Basal βarr2 (M1-C409) | Water | 140Åx150Åx145Å | 25 µs x 5 |
|  | Membrane | 140Åx150Åx145Å | 25 µs x 5 |
| Basal βarr1 (M1-G409)<br>(Truncated) | Water | 140Åx150Åx145Å | 25 µs x 3 |
| Basal βarr2 (M1-P347)<br>(Truncated) | Water | 140Åx150Åx145Å | 25 µs x 3 |
| Basal βarr2 (G6-347)<br>(Truncated) | Water | 140Åx150Åx145Å | 25 µs x 3 |
| Basal-swap βarr1 (M1-C416) | Water | 120Åx120Åx120Å | 25 µs x 5 |
|  | Membrane | 140Åx150Åx145Å | 25 µs x 3 |
| Basal-swap βarr2 (M1-R411) | Water | 120Åx120Åx120Å | 25 µs x 5 |
|  | Membrane | 140Åx150Åx145Å | 25 µs x 3 |
| Basal βarr1 (M1-R418) (T224N) | Membrane | 140Åx150Åx145Å | 25 µs x 3 |
| Basal βarr2 (M1-C409) (T268I) | Membrane | 140Åx150Åx145Å | 25 µs x 3 |

### Coarse-grained Molecular Dynamics Simulations

Coarse-grained molecular dynamics simulations were performed in both aqueous and environment using GROMACS[42] (GROningen Machine for Chemical Simulations) package. The Steepest Descent algorithm[43] was used in the minimization step in all systems. The equilibration phase of the membrane systems was carried out in five consecutive steps. The time intervals in these steps were used as 2 fs, 5 fs, 10 fs, 15 fs, and 15 fs, respectively, and position restraints were applied to all protein atoms with values of 1000, 500, 250, 100, and 50 kJ/mol·nm², respectively. The restraints on membrane lipids in these steps were set as 200, 100, 50, 20, and 10 kJ/mol·nm², respectively. The durations of the equilibration steps were set as 1000 ps, 1000 ps, 1000 ps, 750 ps, and 750 ps. During these simulation periods, the V-rescale[44] thermostat was used to maintain the temperature at 303.15 K, and the pressure was maintained at 1 bar using Berendsen barostat[45]. In aqueous systems, simulations of equilibrium steps of 1000 ps were performed using a time interval of 20 fs. In production simulations, all position restraints on the protein were removed. Parrinello–Rahman[46] pressure coupling with semi-isotropic scheme was used for membrane systems, and isotropic pressure control was used for aqueous systems. The LINCS[47] algorithm was used to maintain hydrogen bonds constant throughout the minimization, equilibration, and production steps. In the production simulation, the integration step was set to 20 fs. At least three independent replicates were performed for each system, with each replicate started using a different velocity distribution and simulated for 25 µs. The resulting coarse-grained trajectories were converted back to atomistic resolution using the CG2AT workflow[48].

The backmapping to atomistic resolution procedure was performed using both the reference atomistic structure and *de novo* reconstruction approach. During the conversion, the Martini 2.0–CHARMM36 mapping scheme was employed, with CHARMM36 [44] as the atomistic force field and TIP3P [45] as the water model. The resulting atomistic structures were subsequently prepared for atomistic analyses through energy minimization and structural relaxation to remove potential steric clashes and unfavorable local geometries.

### Root Mean Square Deviation (RMSD)

Basal βarr1 and βarr2 systems were aligned with their initial frames using backbones of residues G6-P347, and their RMSDs were calculated via VMD[36]. The following formula was used for the analysis.

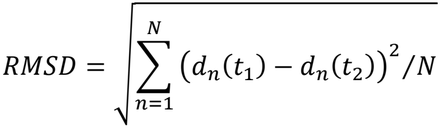

Here, N represents all the atoms in the system, while d_n_(t) indicates the position of atom n at that time.

### Distance Calculation

The distance between selected residues in the N-edge, C-edge, finger-C loop, finger-Gate loop, and gate loop-polar core regions of the basal βarr1 and βarr2 systems was calculated using VMD[36].

### Protein-PIP2 Contact Analysis

Residue-based interactions between basal βarr1 and βarr2 and PIP2 lipids were analyzed using in-house Python code developed with the MDAnalysis library. Throughout the simulation, contacts between atoms of each residue in the protein and PIP2 atoms were determined for each frame using 0.6 nm cutoff distance, considering periodic boundary conditions. All protein-PIP2 atom pairs within this distance were considered as contacts, and the total number of contacts for each residue was saved. The number of contacts obtained for each residue throughout the simulation was calculated and divided by the total number of frames to obtain average number of contacts per residue. These values were then scaled between 0 and 1 using minimum-maximum normalization. Normalized contact values were written in the β-factor column of the PDB file for structural visualization.

Contact analysis between protein (M1-P354 for βarr1 and M1-P347 for βarr2) and the C-tail was performed at the residue level by combining trajectories obtained from independent simulation replicates. Analyses were conducted across all trajectory frames using MDAnalysis. C-terminal regions were divided as proximal (K354-D383 in βarr1 and K348–D383 in βarr2), distal-1 (R393-D401 in βarr1 and L393-D401 in βarr2), distal-2 (D402-G409 in βarr1 and D402-C409 in βarr2), and distal-3 (T410–R418 in βarr1), and the contacts formed by these regions with the rest of the protein were calculated. For each frame, atom pairs located within 0.6 nm or less between atoms in the C-tail and atoms in the protein were defined as contacts, and the total number of atom-to-atom contacts formed by each residue was calculated. The average contact value for each residue was obtained by averaging the contact numbers across all frames. To compare relative contact distributions within different C-tail regions, average contact values were independently scaled for each region using min-max normalization within a 0-1 range. The normalized values were transferred to the β-factor area of the PDB files for structural visualization purposes.

### Membrane Penetration Calculation

In CG simulations, membrane penetration of βarr1 and βarr2 was analyzed at the residue level along the orbit using MDAnalysis. Lipid PO4 phosphate beads were used as the membrane reference, and the center of the membrane was determined from the average Z coordinate of all PO4 beads for each frame. Phosphate beads were separated into upper and lower leaflets according to their location above and below this center, and the average PO4 Z position was calculated for each leaflet. The analysis was performed for residues in the 344-loop of the C-edge (R331-L338 in βarr1 and S331–V338 in βarr2) and 197-loop of the C-edge (F190-S193 in βarr1 and H190–M193 in βarr2). The position of each residue was determined using side-chain beads; for residues lacking side-chain beads, backbone (BB) beads were used. After determining the leaflet where the residue is located relative to the membrane center, the distance between the Z-coordinate of the deepest bead towards the membrane and the average PO4 plane of the corresponding leaflet was calculated as the penetration depth. For residues that did not exceed the PO4 plane, the penetration value was defined as 0 Å, and for residues that entered the membrane, it was defined as a positive value.

### Interdomain Rotation Angle Calculation

To determine the interdomain rotation of proteins, all structures were first aligned with each other using the N-terminal domain as a reference. Principal Component Analysis (PCA) was performed using the structures obtained after alignment, and the analysis was carried out with the gmx covar tool included in the GROMACS package[42]. The first principal component (PC1) obtained was analyzed using the HingeFind algorithm[49] to determine the hinge region and axis of rotation between the domains. Based on the defined axis of rotation, the angle of rotation of the center of mass of the C-terminal domain around this axis for each molecular dynamics trajectory was calculated using our in-house analysis code after alignment with the N-terminal domain as a reference [50]. The calculated interdomain rotation angles were classified so that positive values represented the active conformation, and negative values represented the inactive conformation.

### Global Network Analysis

Protein Structure Network (PSN) analysis was performed using PSNtools/webPSN[51] to characterize residue-level interaction and communication networks, utilizing atomistic trajectories obtained via backmapping. Protein structure networks (PSNs) were created by providing trajectories in dcd format and their first frames in pdb format as input. In this section, residue-residue interaction patterns along the trajectories were calculated, and PSN files defining the connections between residues were obtained. These files were then analyzed using the WebPSN server[51], which helps determine fundamental network features, including hubs, communication pathways, and communities within the protein structure.

On this server, initially, each amino acid residue in the network was defined as a node, and the strength of the interaction between two residues (*I_ij_*) was calculated using the following formula.

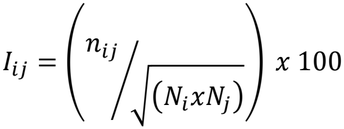

In this formula, *n_ij_* represents the number of atom-to-atom contacts within a 4.5 Å distance threshold between the side-chain heavy atoms of residues i and j; *N_i_* and *N_j_* represent the normalization factors specific to the respective amino acid types. Adjacent remnants at position i ± 2 on the sequence were excluded from the evaluation. The default 50% link-frequency cutoff was used in constructing the persistent interaction network from the MD trajectory, and nodes with at least four links were defined as hubs. To determine long-range communication pathways within the protein, the shortest paths between pairs of nodes in the network were calculated, and the default correlation threshold of 0.8 was applied for movement correlation. The global metapath was generated from the filtered communication paths using recurring links in the path pool, and a default 20% link-recurrence cutoff was used for inclusion in the metapath. In the three-dimensional representation of the metapath, nodes represent amino acid residues, and lines represent communication links between residues; the color and thickness of the links were scaled according to their link recurrence values.

### Selection of the candidate β-arrestin mutations in the COSMIC database

COSMIC data were screened at the sample level to identify tumor samples harboring missense mutations in both ARRB1 and ARRB2. Four samples met this criterion: one endometrioid carcinoma (TCGA-AP-A059-01, COSMIC ID 1783335), one lung adenocarcinoma (019, COSMIC ID 2640423), and two melanomas (YUPROST, COSMIC ID 2013571; TCGA-ER-A19P-06, COSMIC ID 2121726). The endometrioid carcinoma sample was excluded because it carried two missense mutations in ARRB1 (p.K403N and p.R312H). Although both melanoma samples carried exactly one missense mutation in each gene, their ARRB1 variants (p.G309S and p.G336R) were each reported only once in COSMIC, whereas p.T224N was observed in three independent samples. This higher recurrence provided additional support for prioritizing p.T224N as a potentially non-incidental variant The selection of the lung adenocarcinoma sample was further supported by previous literature reporting opposing roles of non-visual β-arrestins in lung cancer progression [30], providing a biological rationale for investigating variants in both proteins within the same disease context. Accordingly, lung adenocarcinoma sample 019 (COSMIC ID 2640423), harboring ARRB1 p.T224N and ARRB2 p.T268I, were selected for further analysis.

## Results and Discussion

### The C-tail differentially modulates the conformational dynamics of activation-related regions in β-arr1 and β-arr2 in solution

We first investigated the conformational dynamics of the two arrestin isoforms in aqueous environment and assessed how sequence differences within the C-tail contribute to their distinct dynamic behavior.

The C-tail can be divided into 3 segments (proximal, distal 1, distal 2 in both isoforms, and a further distal 3 segment in longer β-arr1) (Figure 1) that have sequence-specific features: e.g. the proximal segment of β-arr1 (P347-D383) is shorter than that of β-arr2 (P354-D383) (Figure 1) and the percentage of negatively charged residues is higher in β-arr1 (31%) than in β-arr2 (22%). Analysis of the trajectory replicas shows that, in both isoforms, the proximal segment of the C-tail predominantly fluctuates around the three-element region, forming interactions with positively charged residues (R99, R103, R106 and K107 in β-arr1, and R100, R104, R107 and K108 in β-arr2) and extending toward the N-edge in β-arr1 (Figure S1, green dashed line). More pronounced isoform-specific differences were observed in the distal segments. In β-arr2, distal segments 1 (Figure S1) and 2 establish more frequent contacts with the gate loop, middle loop, and lariat loop (Figure 2, green dashed lines). In addition, distal segment 2 can also interact with the βXVI strand (Figure 2, bottom panel), a contact that is not observed in β-arr1. Overall, β-arr2 samples a broader conformational space than β-arr1, indicative of enhanced conformational dynamics and consistent with recent experimental findings [25].

**Figure 2.**
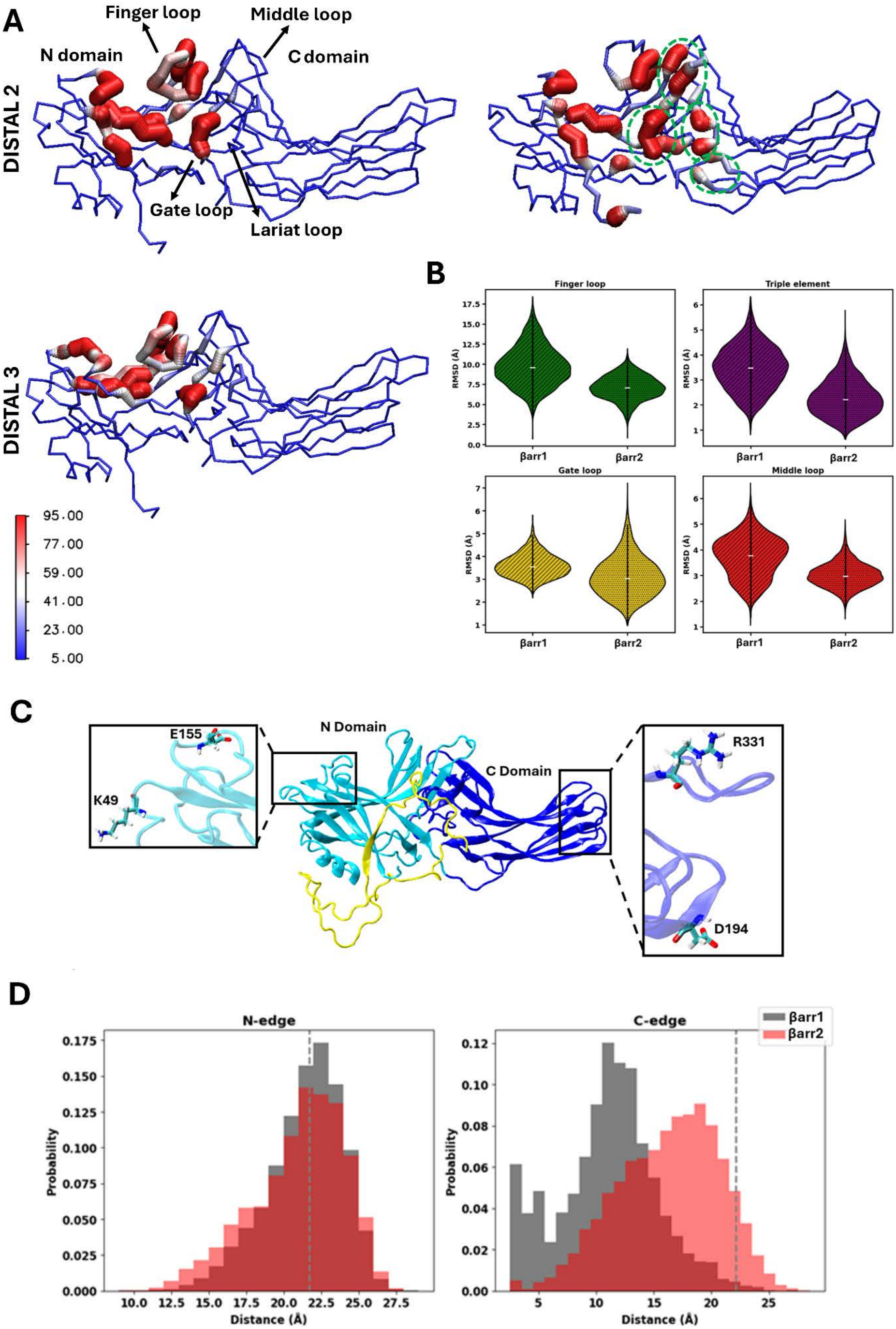
Conformational dynamics of the C-tail, activation-related regions and the opening of the N/C edges in β-arr1 and β-arr2 in aqueous environment. **(A)** Contact numbers of the proximal (top panel), distal 1, distal 2 and distal 3 segments (for β−arr1) made with surrounding regions that fall within 6 Å cutoff of the corresponding segment. Regions that display differences between the two isoforms are shown in dashed circle for β-arr1 (left) and β-arr2 (right). **(B)** Violin plots showing the distribution of RMSDs for key functional regions—the finger loop, three element, gate loop, and middle loop—in β-arr1 and β-arr2. The data were obtained by combining all simulation replicates. **(C)** Probability distributions pertaining to distances between selected residue pairs at the N-edge (K49-E155 in β-arr1, K50-E156 in β-arr2) and C-edge (D194-R331 in β-arr1, and D195-R332 in β-arr2), calculated over all simulation trajectories.

In contrast, in β-arr1, distal segment 1 (R393-D401) (Figure S1), distal segment 2 (D402-G409), and distal segment 3 (T410-R418) predominantly extend along the concave surface of the N-domain. Notably, distal segment 1 (Figure S1) primarily interacts with the base of the middle loop. The preferential alignment of the β-arr1 C-tail along the concave surface of the N-domain is consistent with previous long-timescale atomistic simulations (Wesley *et al*., 2022).

The greater propensity of the β-arr2 C-tail to interact with the gate loop at the N/C-domain interface and the lariat loop within the C-domain compared with β-arr1 suggests that the two isoforms may differ in their intramolecular communication pathways connecting the N- and C-domains. To investigate this possibility, we analyzed potential communication networks across the entire protein as explained in detail in the Methods section. Indeed, paths with frequencies greater than 50% were observed in the C-domain of β-arr2 in four out of the five replicates, compared with only two out of five replicates for β-arr1 (Figure S2 and S3). This points to a stronger N-C coordination possibly mediated by the tail in β-arr2.

Moreover, the isoform-dependent interaction of the C-tail with activation-related regions suggests an impact on their local conformational dynamics. Indeed, our analysis showed that the closer localization of both the distal 1 and distal 2 segments to the gate, and lariat loops in β-arr2 coincides with reduced flexibility of these regions compared with β-arr1 (Figure 2B). Overall, these findings suggest that the C-tail contributes more substantially to shielding activation-related regions in β-arr2 than in β-arr1 (Figure S4 for individual replicates).

The C-edge of arrestin, which is primarily involved in membrane interaction, also differs in sequence between the two isoforms. Notably, β-arr1 has a longer C-edge containing a higher number of hydrophobic residues (^191^LMSDKPLHLEAS^202^ and ^331^RGGLLGDLASSDVAV^345^) compared with β-arr2 (^186^ETTRHFLMSDRSL^198^ and ^330^VSRGGDVSVEL^340^). We set out to quantify the exposure of these regions in solution by calculating the distances between D194 and R331 in β-arr1 (D195-R332 in β-arr2), located at the C-edge, corresponding to the 197-loop and 344-loop, respectively. We also measured pair distances between residues K49 and E155 in β−arr1 (K50-E156 in β-arr2) located at the N-edge. All of them sampled smaller distances than in the respective crystal structures (Figure 2C, dashed lines) in both isoforms, reflecting an adaptation to the aqueous environment. Comparing the two isoforms, no significant modulation is found for the N-edge, whereas the C-edge adopts a more open conformation in β-arr2 than in β-arr1 in solution (Figure 2C). This may be due to presence of relatively fewer hydrophobic residues in β-arr2 than β-arr1 (Figure S5 for individual replicates).

### β-arr1 and β-arr2 exhibit distinct interdomain rotation angle preferences in aqueous environment

To the best of our knowledge, all currently available crystal structures of basal β-arr1 and β-arr2 were determined using constructs with truncated C-tails to facilitate crystallization[52]. The only exception is the study by Maharana et al, in which a full-length β-arr2 construct was crystallized. However, the structure was stabilized by an antibody, and a substantial portion of the C-tail remained unresolved [53]. In all these structures, the interdomain rotation angle is measured as approximately 0°, consistent with a canonical basal conformation. Nevertheless, it remains unknown whether the presence of an intact, unrestrained C-tail that differently interacts with activation related regions might influence the interdomain rotation angle in β-arr1 and β-arr2. To address this question, we measured the interdomain rotation angle in trajectories of β-arr1 and β-arr2 with full-length C-tail and in the absence of any stabilizing antibody. Our simulations reveal that basal β-arr1 and β-arr2 exhibit distinct interdomain rotation angle preferences, suggesting that the full-length C-tail differentially modulates the conformational landscape of the two isoforms even in the absence of receptor or membrane binding.

The average domain rotation angle of β-arr1 fluctuates around 0°, whereas β-arr2 samples more negative rotation angles (Figure 3A, B) (Figure S6 for individual replicates). In a study investigating the arrestin activation mechanism, the interdomain rotation angle calculated from atomistic trajectories of visual arrestin was shown to correlate with the distance between the gate loop and the polar core[54]. Accordingly, smaller gate loop-polar core distances were associated with more inactive-like conformations. To examine whether the relationship between global rearrangement and local modulation observed in the atomistic trajectories is also preserved in the coarse-grained trajectories, we measured the same distance (Figure 3C) in the coarse-grained simulations and consistently confirmed that, in β-arr2, this distance is shorter than in β-arr1 and in the crystal structures representing the basal-state (Figure 3D) (Figure S7 for individual replicates). This behavior observed in β-arr2 may arise from the ability of its C-tail, as described in the previous section, to constrain activation-related regions, such as the gate and lariat loops, within an inactive-like conformational state.

**Figure 3.**
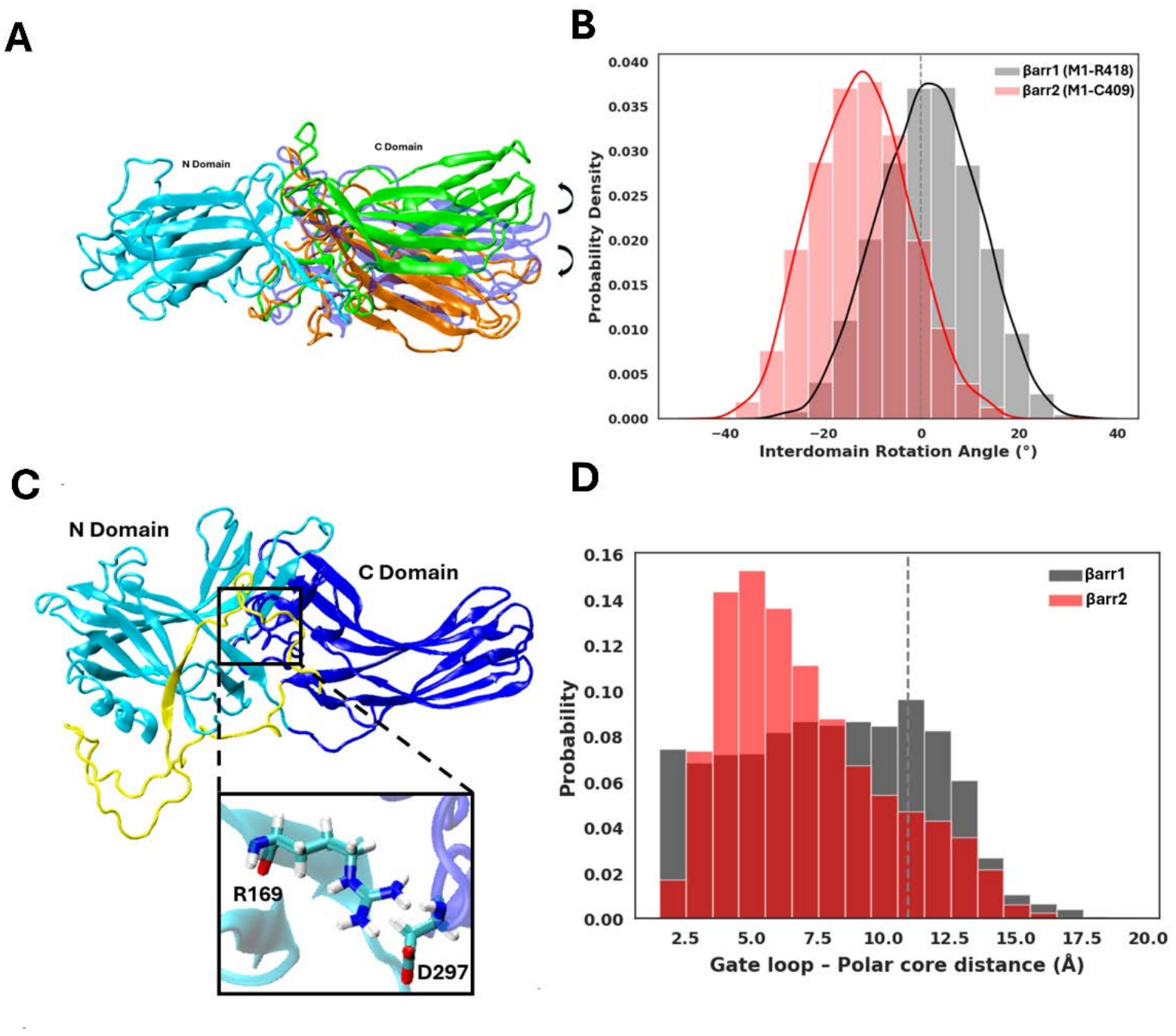
Interdomain rotation angle and the gate loop-polar core distance distributions of β-arr1 and β-arr2 in solution. **(A)** Schematic representation of negative (clockwise) and positive rotation (counterclockwise) on the 3D structure of arrestin. Blue, orange and green correspond to basal, negative and positive interdomain rotation angles. **(B)** Probability density distributions of interdomain rotation angles for β-arr1 and β-arr2, calculated by combining all simulation trajectories. The dashed vertical lines indicate the interdomain rotation angles measured in basal arrestin crystal structures, which serve as a reference system. **(C)** The residues used to measure the distance between the polar core and the gate loop are shown. **(D)** Probability density distributions of the distance between the gate loop (D297 in β-arr1, D298 in β-arr2)) and the polar core residue (R169 in β-arr1, R170 in β-arr2), calculated by combining all simulation trajectories. The dashed vertical line denotes the same distance measured in the crystal structures of the basal state.

### C-tail truncated constructs reveal the impact of the C-tail on the interdomain rotation state

Given that β-arr2 predominantly adopts negative interdomain rotation angles under basal conditions, we sought to investigate the contribution of the C-tail to this conformational preference by truncating up to residue P347, generating the M1–P347 construct to mimic the splice variant of visual arrestin, p44 (PDB ID: 3UGU) (Figure 4A, left).

**Figure 4.**
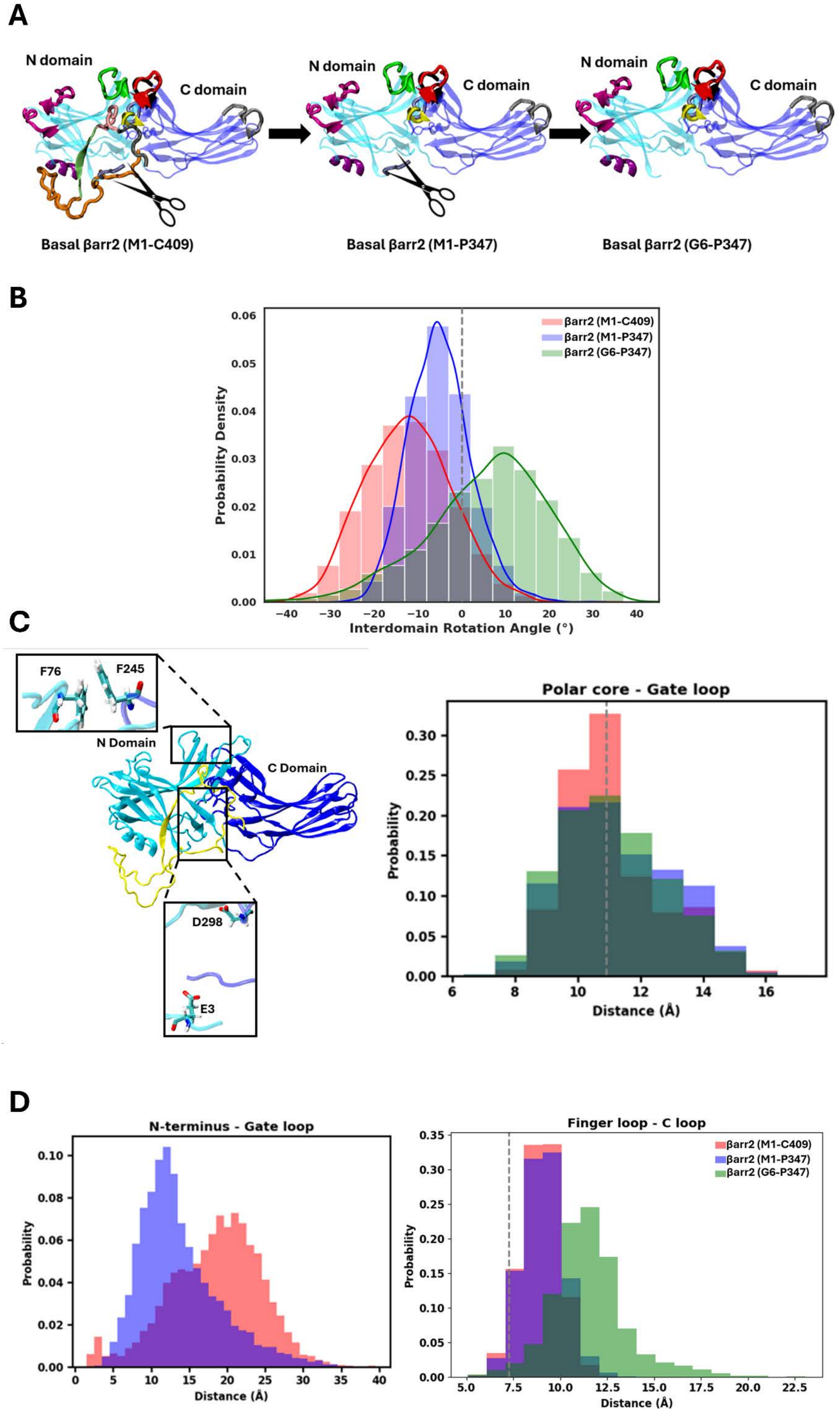
Effects of C-terminal and N-terminal truncation on interdomain rotation angle and conformational dynamics of β-arr2. **(A)** Depiction of structures illustrating the progressive truncation strategy. The full-length protein (M1–C409) is shown on the left, C-terminal truncated construct (M1–P347) in the middle, and N-terminal/C-terminal truncated construct (G6–P347) on the right. Scissors indicate the truncation sites. **(B)** Probability distributions of interdomain rotation angles for β-arr2 constructs (M1–C409, M1–P347, and G6–P347), obtained by combining all simulation trajectories. **(C)** Residues used to measure the distance within the aromatic core (F76 and F245 in β-arr2) and the N-terminus and the gate loop (E3 and D298 in β-arr2). **D)** Probability distance distributions between selected residue pairs defining key regulatory interactions. Distance between residues Left: in the polar core (R170) and the gate loop (D298) in β-arr2. Right: in the N-terminus(E3) and gate loop(D298) in β-arr2. Dashed vertical lines indicate corresponding distances measured in basal arrestin crystal structures. **(E)** Probability distance distributions between residue pairs in the finger loop(F76) and the C-loop(F245).

As a result, the distribution of interdomain rotation angles shifts toward higher values (Figure 4B) (Figure S8 for individual replicates). Correspondingly, in this construct the distance between the polar core and the gate loop slightly increases (Figure 4C). Moreover, upon C-tail truncation, residues located at the N-terminus (residues M1–P5) approach the gate loop, particularly through interactions involving E3 and D298 located on the N-terminus and the gate loop, respectively (Figure 4C and E). This observation suggests that the N-terminus might also contribute to the regulation of the interdomain rotation angle. To test this hypothesis, the first five residues were additionally removed from the M1–P347 construct (Figure 4, middle), generating the G6–P347 construct (Figure 4, right). Interestingly, this construct sampled substantially more positive, pre-activated interdomain rotation angles (Figure 4B) (Figure S8 for individual replicates). Indeed, inspection of crystal structures exhibiting either basal or active-like interdomain rotation angles reveals that the first five residues of arrestin are absent [52]. Although this unstructured region was likely removed to facilitate crystallization, our results indicate that it can also affect the dynamics of the gate loop, highlighting a previously unappreciated role of the N-terminal residues in modulating arrestin activation-related dynamics. Finally, to determine whether the observed increase in the interdomain rotation angle arises from modulation of the N/C-domain interface, we employed a reaction coordinate previously used for this purpose, defined by the distance between the finger loop (Cα of F76) and C-loop (Cα of F245); the distance is increasing upon activation[55]. Herein, a similar modulation is verified for the G6-P347 construct (Figure 4D) (Figure S9 for individual replicates). Collectively, these results demonstrate that the conformational changes observed in our coarse-grained molecular dynamics simulations are consistent with available experimental and atomistic simulation data, supporting the ability of the CG model to capture functionally relevant conformational transitions in arrestin.

As with β-arr2, we investigated the impact of the C-tail on the conformational dynamics of β-arr1. β-arr1 possesses a longer C-tail than β-arr2, with additional residues constituting the distal 3 segment (Figure 1B). Trajectory analysis revealed that this segment orients toward the β-strands accommodating the finger loop as revealed by the contact analysis (Figure 2A), approaching these strands from the back of the protein, near the back loop. This observation is particularly interesting in light of the findings of Maharana et al. [49], who showed that the C-tail of the atypical receptor D6R, in complex with β-arr2, also interacts with a similar region. Given that this region lies at the N/C-domain interface, where changes in structural constraints have been associated with arrestin activation, we hypothesized that interactions involving the distal 3 segment may influence the interdomain rotation angle preference of β-arr1. To test this hypothesis, we generated a truncated construct lacking the distal 3 segment (Figure 5B) and performed additional simulations. Removal of this segment shifted the distribution of interdomain rotation angles toward more negative values (Figure 5C; individual replicates are shown in Figure S10). Therefore, these results suggest that the distal 3 segment contributes to the modulation of the interdomain rotation angle in β-arr1 and may help stabilize its basal conformational state.

**Figure 5.**
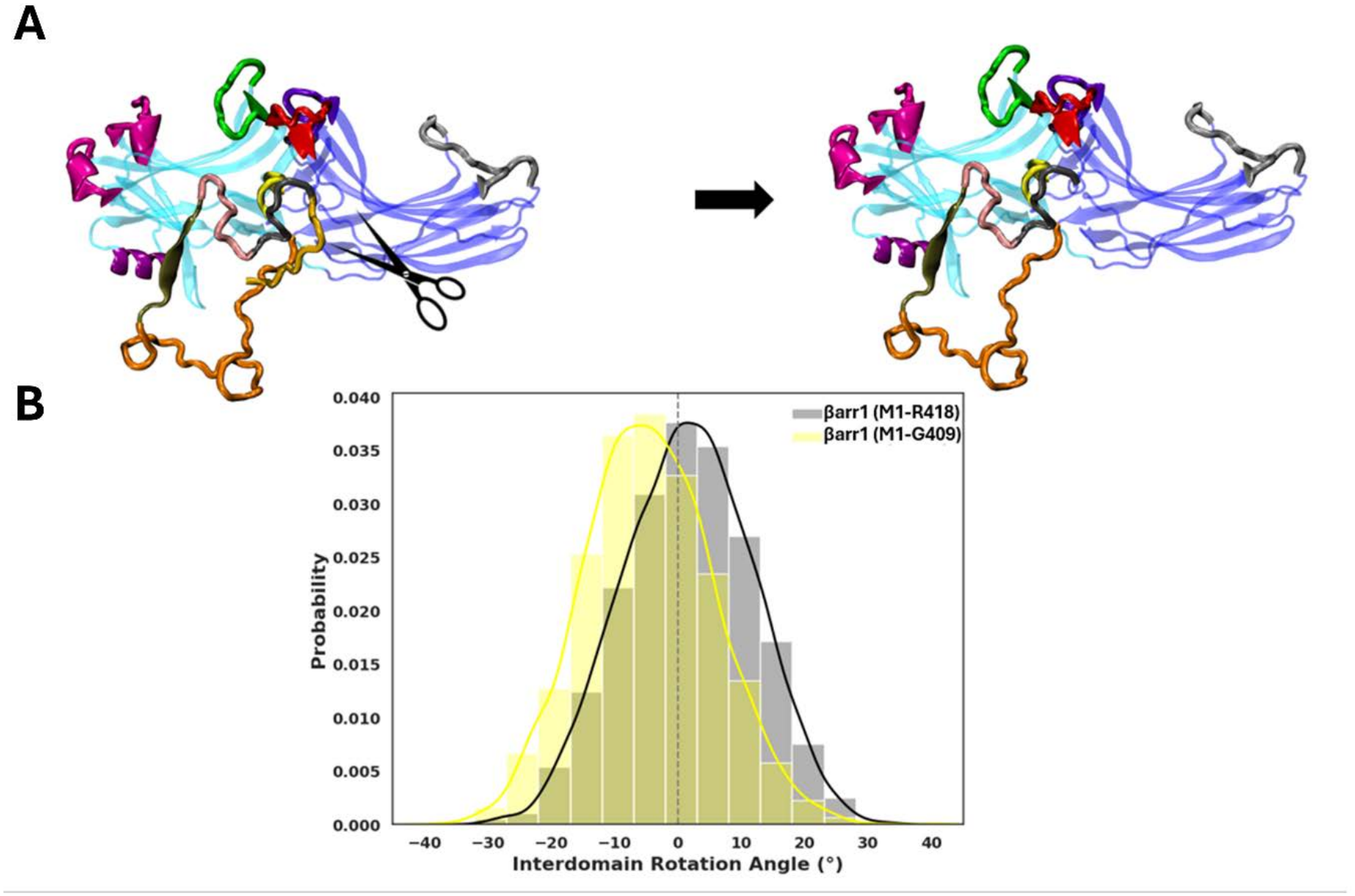
Effect of distal C-terminal truncation on the interdomain rotation angle preference of β-arr1. **(A)** Depiction of structures illustrating the truncation of the distal C-terminal segment of β-arr1, which is absent in β-arr2. The full-length protein (M1–R418) is shown on the left, while the truncated construct lacking the distal 3 (M1– 409) is shown on the right. The scissor indicates the truncation site. **(B)** Probability density distributions of interdomain rotation angles for full-length β-arr1 (M1–R418, gray) and the truncated construct (M1–G409, yellow), obtained by combining all simulation replicates. The dashed vertical line indicates the interdomain rotation angle observed in the basal arrestin crystal structure.

### Swapping the C-tails shifts the conformational dynamics of the two isoforms toward each other

The C-tail is the region that exhibits the highest sequence divergence between β-arr1 and β-arr2, and as demonstrated in the previous sections, it plays a critical role in shaping the conformational dynamics of both arrestin isoforms. Taken together, these observations suggest that exchanging the C-tail between the two isoforms may cause each isoform to adopt conformational features characteristic of the other. To test this hypothesis, we generated chimeric constructs, β-arr1-swap and β-arr2-swap, in which the proximal, distal 1, 2 and 3 segments of the two isoforms were exchanged as described in detail in the Methods section.

In the β-arr1-swap system, replacement of the native β-arr1 C-tail with that of β-arr2 increased contacts of distal segments 1 (Figure S11) and 2 with the gate loop, the concave surface of the N-domain, and the three-element region. Conversely, in the β-arr2-swap system, introduction of the β-arr1 C-tail reduced contacts of distal segment 1 (Figure S11) and 2 with the gate, middle, finger, and lariat loops. Notably, the contact pattern of distal segment 1 (Figure S11) remains similar to that in native β-arr2, potentially reflecting its greater sequence conservation, compared to distal 2 segment, between the two isoforms. (Figure 1B). Interestingly, upon replacement of the β-arr2 C-tail with that of β-arr1, distal segment 3 formed contacts with the βXVI strand, a region that was not explored by distal segment 3 in native β-arr1. These results suggest that the protein core also plays a role in shaping the isoform-specific determinants of arrestin C tail dynamics.

We then investigated how C-tail exchange affects the flexibility of activation-related regions. Natively, the regions highlighted in Figure 6C exhibit greater flexibility in β-arr1 than in β-arr2 as shown in Figure 2B. Notably, C-tail swapping reversed the isoform-specific dynamic behavior. β-arr2-swap displayed a conformational profile similar to that of β-arr1, especially in the middle loop and three-element region, whereas β-arr1-swap exhibited diminished flexibility and adopted β-arr2-like dynamics in the same regions (Figure S12, individual replicates).

**Figure 6.**
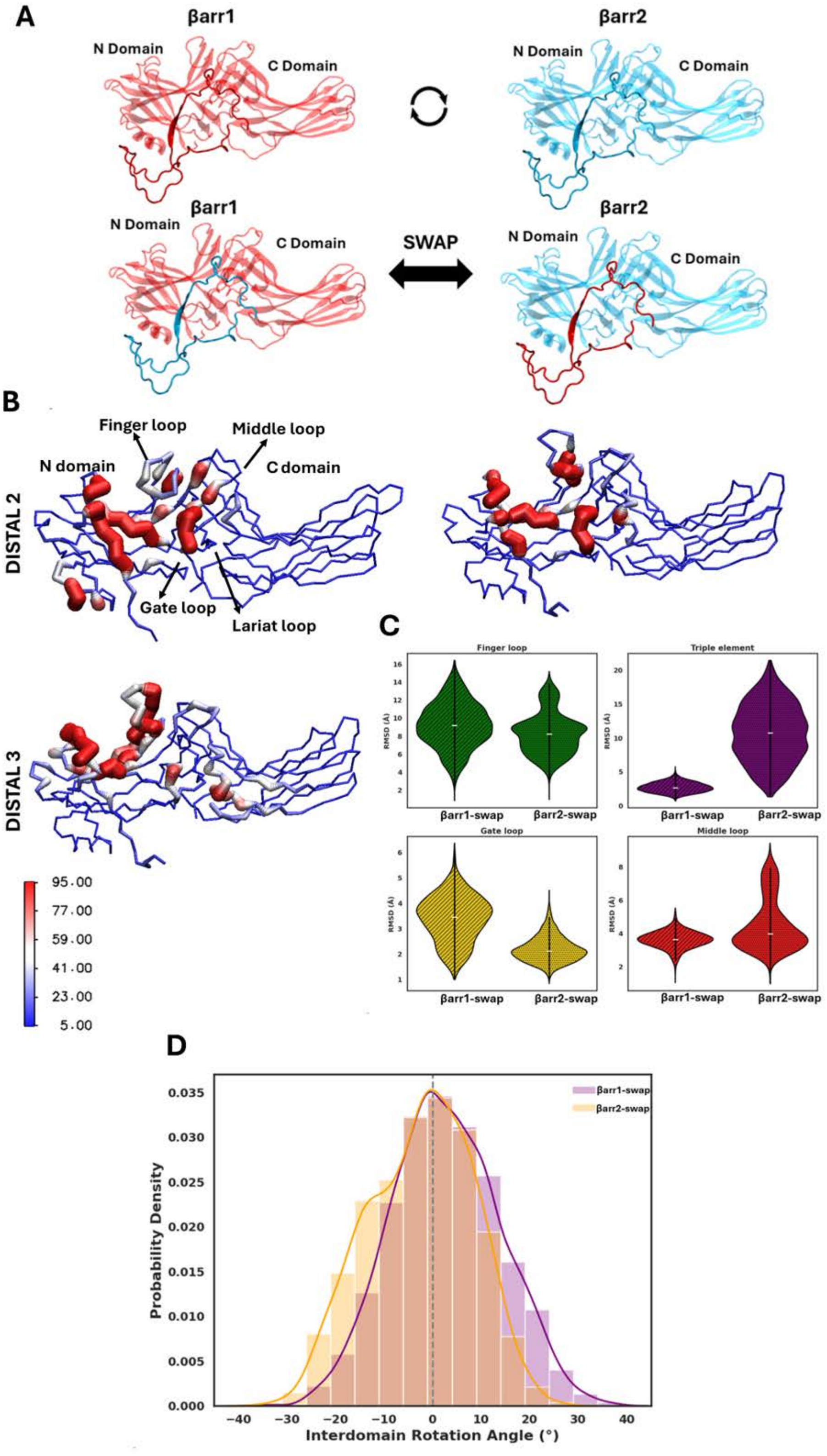
Effects of C-tail swapping on conformational dynamics and interdomain rotation angle of β-arr1 and β-arr2 **(A)** Depiction of C-terminal tail swap between β-arr1 (β-arr1-swap with β−arr2 C tail) and β-arr2 (β-arr2-swap with β-arr1 C tail). The top panel shows the original structures of β-arr1 (red) and β-arr2 (blue), while the bottom panel illustrates the swapped constructs, where the C-terminal tails are exchanged between the two isoforms. **(B)** Contact numbers of the proximal (top panel), distal 1, distal 2 and distal 3 segments (only for β−arr1) made with surrounding regions that fall within 6 Å cutoff of the corresponding segment. Regions that display differences between the two isoforms are shown in dashed circle for β-arr1-swap (left) and β-arr2-swap (right). **(C)** Violin plots of RMSD distributions for key functional regions (finger loop, three element, middle loop, and gate loop) in the swapped constructs, calculated by combining all simulation replicates. **(D)** Probability distributions of the interdomain rotation angles for the swapped β-arr1 and β-arr2 systems.

We next examined whether C-tail swapping influences the interdomain rotation angle. Interestingly, the distribution of interdomain rotation angles in β-arr2-swap shifts toward more positive values, a β-arr1-like behavior. Conversely, although the effect was less pronounced than in β-arr2, β-arr1-swap exhibits a shift toward more negative rotation angles (Figure S13 for individual replicates). The angle shift in β-arr2-swap may arise from reduced interactions between the swapped C-tail and the gate and lariat loops compared with the native β-arr2 C-tail, potentially relieving the constraints imposed by the C-tail on these activation-related regions. Taken together, these results demonstrate that the C-tail plays a key role in regulating both local conformational dynamics and global structural properties of non-visual arrestin isoforms.

### Distinct domains mediate PIP2-dependent membrane binding in β-arr1 and β-arr2

Since arrestins shuttle between the cytoplasm and the plasma membrane, we investigated how their conformational dynamics are coupled to and modulated by interaction with the membrane environment. To this end, a single arrestin molecule was initially placed randomly in the aqueous phase, and its spontaneous interactions with the membrane were monitored. In all simulations, both arrestin isoforms adsorbed onto the membrane surface. In each recognition event, membrane association was initiated by interactions with PIP2 molecules. Following adsorption, PIP2 molecules progressively accumulated around the protein (Figure 7A). These observations agree with the findings of Grimes et al.[53,12], where β-arrestins have been shown to spontaneously bind to the plasma membrane, driven by PIP2 lipids.

**Figure 7.**
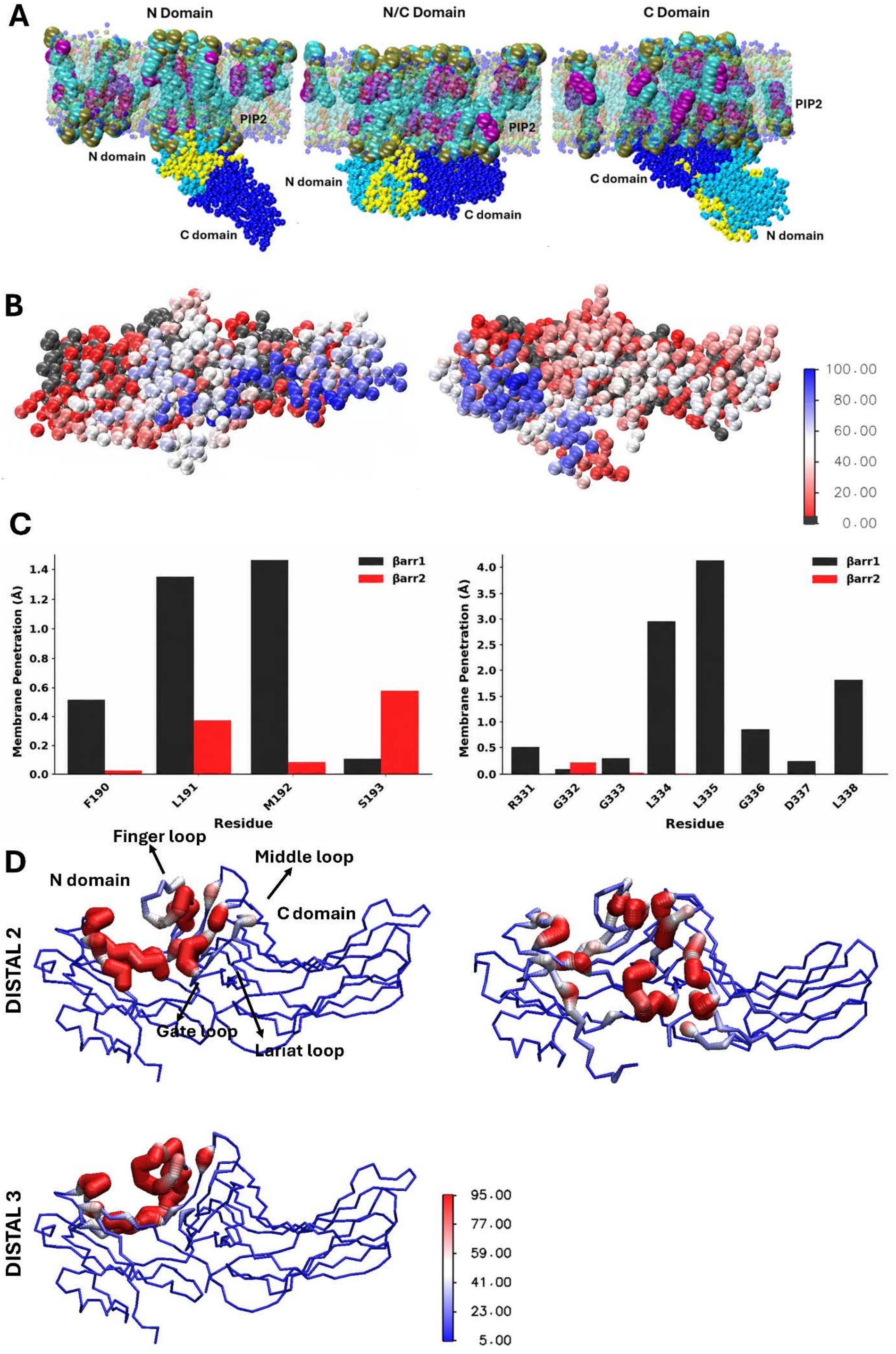
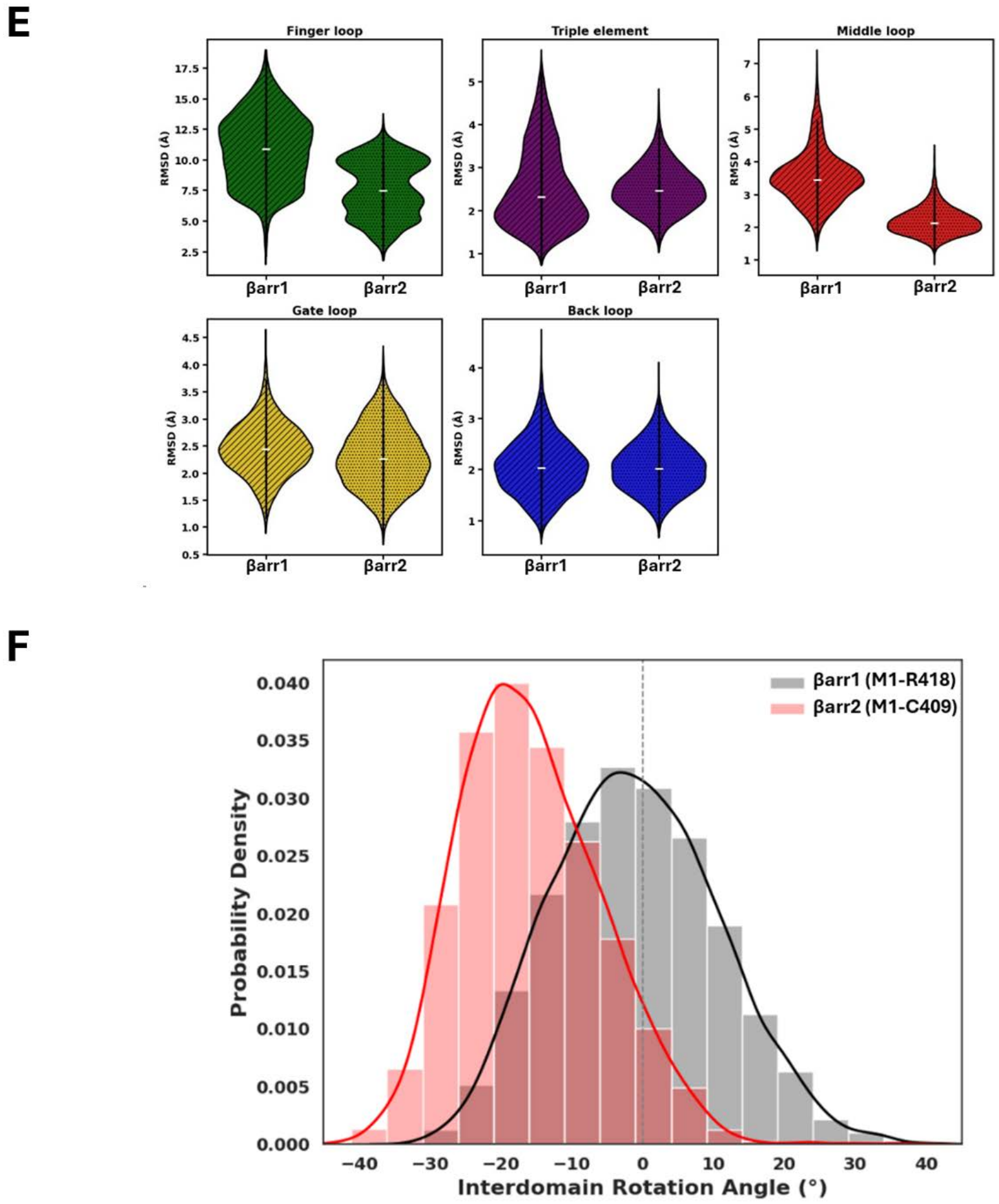
Conformational dynamics of activation-related regions of β-arr1 and β-arr2 at the membrane. **(A)** Depiction of alternative adsorption preferences of β-arr1 and β-arr2. Case 1, Case 2 and Case 3 represent adsorption modes in which arrestins interact with the membrane through the N-domain, both N and C domains, and the C domain, respectively. **(B)** Spatial distribution of PIP2 contacts shown on the 3D surface of β-arr1 (left) and β-arr2 (right). Red corresponds to regions with no PIP2 contacts, whereas blue corresponds to regions frequently contacted by PIP2 molecules. **(C)** Membrane penetration depths of N- (left) and C-edges (right) of β-arr1 and β-arr2 at the membrane calculated as the distance between the PO_4_ groups of membrane lipids and the side chains of corresponding amino acids. **(D)** Contact numbers of the proximal (top panel), distal 1, distal 2 and distal 3 segments (β−arr1) made with surrounding regions that fall within 6 Å cutoff of the corresponding segment. Regions that display differences between the two isoforms are shown in dashed circle for β-arr1 (left) and β-arr2 (right). **(E)** Violin plots showing the distribution of RMSD values for key functional regions—the finger loop, three element, gate loop, middle loop and back loop in β-arr1 and β-arr2. The data were obtained by combining all simulation replicates. **(F)** Probability density distributions of interdomain rotation angles for β-arr1 and β-arr2, calculated by combining all simulation trajectories. The dashed vertical lines indicate the interdomain rotation angles measured in basal arrestin crystal structures, which serve as a reference system.

Interestingly, the two isoforms exhibit distinct membrane adsorption preferences in our simulations. Specifically, β-arr1 predominantly adsorbs through the concave surface of its C-domain and the nearby C-edge region (four replicates out of five), whereas β-arr2 preferentially recognizes the membrane through the concave surface of the N-domain (three out of five replicates) or from both domains (N/C domain, two out of five replicates) (Figure 7A). The adsorption preference observed for β-arr1 is consistent with previous experimental observations reported by Kuramoto et al.[57] and Killeen et al[12]. All these adsorption patterns are mediated by PIP2 lipids, as shown in Figure 7B. Once the protein adsorbs to the membrane, PIP2s accumulate around the corresponding surface. Contacts are calculated as specified in Methods.

Consistent with these distinct adsorption modes, changes in edge dynamics were also observed. In β-arr1, residues L334, L335, and L338 in the 344-loop, as well as F190, L191, and M192 in the 197-loop, exhibit deeper membrane penetration than in β-arr2 (Figure 7 C). Membrane penetration was calculated as the distance between the side chains of amino acids and phosphates of the lipids as described in detail in Methods.

We next examined whether membrane adsorption might alter interactions between the C-tail and the protein surface. We found that membrane adsorption substantially affects the behavior of β-arr2, particularly that of the distal 1 and 2 segments lying on its N-domain mostly engaged in adsorption. Specifically, in β-arr2, interactions of distal 1 segment with the finger and middle loops are enhanced compared to aqueous environment, while distal 2 forms more contacts with the lariat loop, the β-strand, and βXVI strand (Compare middle panel in Figure 2A and Figure 7D). In contrast, in β-arr1 the distal 3 segment engages less extensively with the concave surface of the N-domain and the β-strands harboring the finger and middle loops. This in turn reduces the flexibility of activation related regions in β-arr2 in the membrane environment (Figure 7E) (Figure S15 for individual replicates).

Finally, we investigated whether membrane adsorption might influence global conformational properties such as the interdomain rotation angle. We found that in both isoforms, membrane association shifts the distribution of interdomain rotation angles toward more negative values compared with those observed in aqueous solution (Figure 7F), with β-arr2 sampling more negative rotation angles than β-arr1. Given that negative interdomain rotation angles are associated with inactive arrestin conformations, these findings suggest that membrane adsorption alone is insufficient to trigger arrestin activation in the absence of GPCR engagement, consistent with the conclusions of Killeen et al.[12] (Figure S16 for individual replicates)

To further assess the contribution of the C-tail to the isoform-specific membrane adsorption modes, we repeated the membrane simulations using C-tail-truncated β-arr1 (M1-H353), and β-arr2 (M1-P347). The former is known as the preactivated form[58]. Notably, truncation of the C-tail in β-arr1 shifts its membrane adsorption from predominantly C-domain-mediated mode toward N-domain-mediated adsorption. This finding is consistent with the results of Killeen et al.[12], who demonstrated that mutant-induced pre-activation of β-arr1 shifts its membrane adsorption preference from the C-domain toward the finger loop on the N-domain. In contrast, C-tail truncation produced no substantial change in β-arr2 (Figure S17). These findings suggest that the C-tail plays a role in determining the membrane-binding orientation of β-arr1.

### β-arr1 and β-arr2 mutants identified in the same patient sample in the COSMIC database exhibit distinct dynamics compared with their respective wild-type proteins

Given the involvement of non-visual arrestins in cancer development[29], we investigated whether and how mutations in these proteins may influence C-tail dynamics. We aimed to investigate mutations in both isoforms within the same disease background.

To this end, we screened the COSMIC database to identify tumor samples in which mutations in β-arrestin-1 (β-arr1) and β-arrestin-2 (β-arr2) co-occurred, as detailed in the Methods section. Based on this criterion, β-arr1 T224N and β-arr2 T268I were identified in the same lung cancer patient sample and prioritized for further investigation because two isoforms have been reported to play opposing roles in lung cancer [29,30].

Both mutations are located near the C-edge, within the β-strand leading toward the C-loop (Figure 8A). By running simulations in the same membrane environment used for wild type proteins, we found that C-tail contacts with the protein surface differ between the wild type and mutant proteins. Namely, in β-arr1^T224N^, the distal 1 segment forms more contacts with the gate loop and the N-concave surface compared with the wild-type protein. Similarly, distal 2 forms more contacts with the lariat loop, while distal 3 exhibits increased contacts with the finger, middle and the gate loop (Figure 8B). In contrast, in β-arr2^T268I^, the distal 1, and distal 2 segments formed fewer contacts with the gate, middle, and finger loops compared with the wild-type protein (Figure 8B).

**Figure 8.**
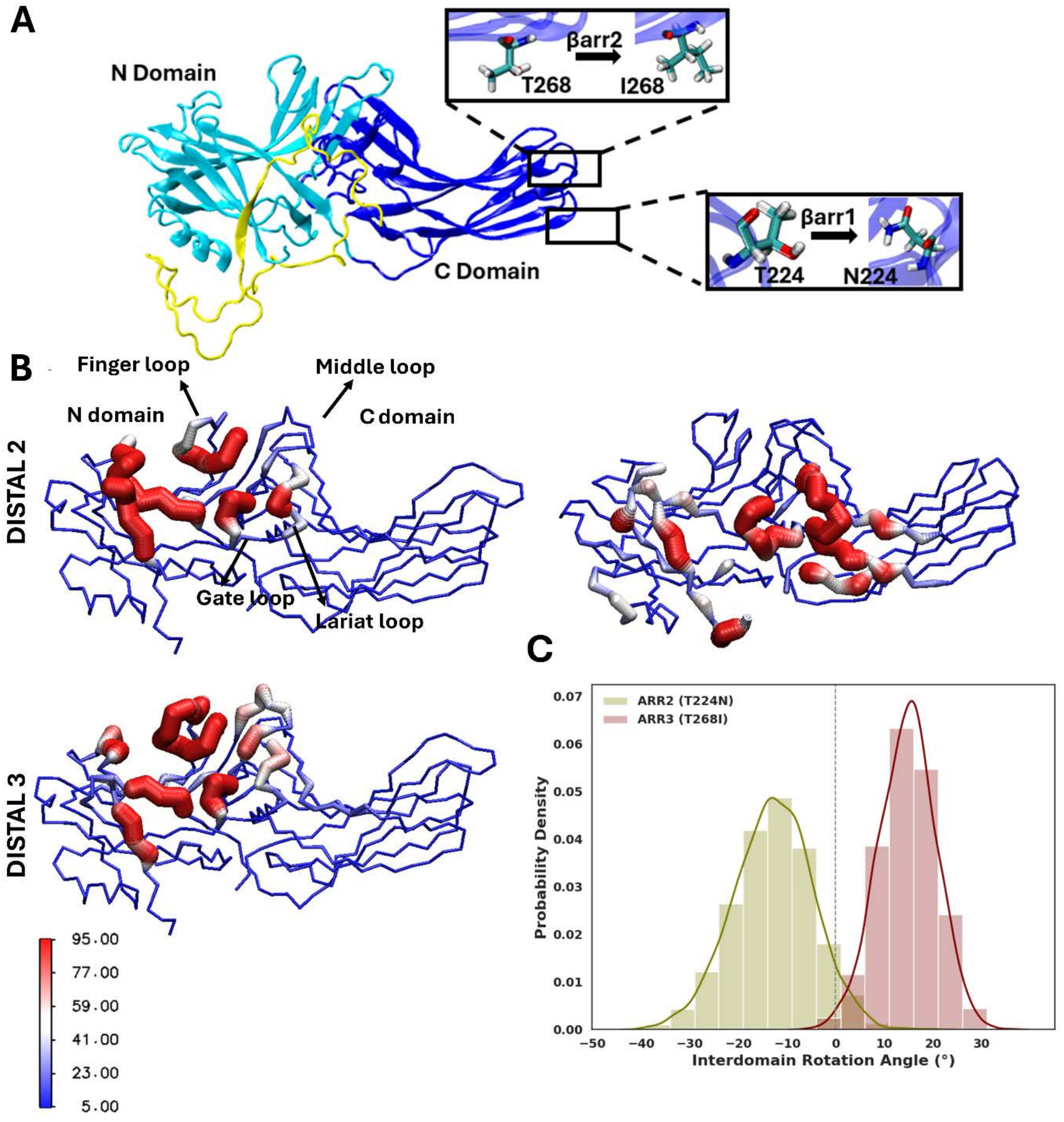
Conformational dynamics of the C-tail, activation-related region, and interdomain rotation angle in β-arr1^T224N^ and β-arr2^T268I^ in membrane environment. **(A)** Depiction of the mutated residues on the 3D structure of arrestin (PDB ID:3P2D). **(B)** Contact numbers of the proximal (top panel), distal 1, distal 2 and distal 3 segments (for β−arr1) made with surrounding regions that fall within 6 Å cutoff of the corresponding segment. Regions that display differences between the two isoforms are shown in dashed circle for β-arr1 (left) and β-arr2 (right). **(C)** Probability density distributions of interdomain rotation angles for β-arr1^T224N^ and β-arr2^T268I^, calculated by combining all simulation trajectories. The dashed vertical lines indicate the interdomain rotation angles measured in basal arrestin crystal structures, which serve as a reference system.

Having observed differences in C-tail interactions with the protein surface in the mutant proteins, we investigated whether these changes affected the interdomain rotation angle. As discussed in previous sections, reduced interactions of the C-tail with activation-associated regions located at the interface between the N- and C-domains, such as the gate loop and lariat loop, favor adoption of conformations with more positive interdomain rotation angles. Consistent with these observations, mutant β-arr2 exhibits more positive, active-like interdomain rotation angles, whereas mutant β-arr1 displays more negative rotation angles (Figure S19 for individual replicates) with respect to wild type protein. Overall, both C-tail dynamics and interdomain rotation angles differ between the mutant and wild-type arrestins in the membrane environment. Given that distinct interdomain rotation angles stabilize different arrestin conformational scaffolds, potentially favoring interactions with different protein partners, these mutations may alter the interaction profiles of the mutant arrestins relative to their wild-type counterparts. Interestingly, β-arr1 and β-arr2 have been reported to exert opposing effects on cancer progression through their interactions with distinct signaling pathways. Consistent with this functional divergence, our findings reveal opposing dynamic behaviors in the two non-visual arrestins harboring mutations identified in the same lung adenocarcinoma sample. Together, these findings suggest that mutations may differentially modulate C-tail dynamics and, consequently, the global conformational dynamics of β-arr1 and β-arr2, potentially contributing to isoform-specific functional modulation within the same disease context.

## Conclusion

Experimental characterization of arrestin C-tail remains challenging because it does not adopt a stable secondary structure. Beyond the experimental limitations, capturing the conformational ensemble sampled by the C-tail across the protein surface is also computationally demanding using conventional atomistic molecular dynamics (MD) simulations, highlighting the need for computational approaches that enhance conformational sampling. Yet, the limited experimental evidence regarding the regions of the protein surface that the C-tail may preferentially occupy makes it difficult to define an appropriate reaction coordinate a priori to guide enhanced sampling. Therefore, in this study, we employed coarse-grained (CG) molecular dynamics simulations to enhance conformational sampling without requiring the prior specification of reaction coordinates. Instead, we modified the restraint strategy by selectively removing restraints from the C-tail and regions associated with arrestin activation, thereby allowing the protein to explore a broader conformational landscape. Importantly, the resulting conformational changes were consistent with previously reported experimental observations, supporting the utility of this approach for investigating arrestin conformational dynamics.

In addition to the methodological advances, we obtained insights into conformational dynamic modulations that had not previously been characterized in relation to the C-tail at the isoform level. We demonstrate that C-tail dynamics differ between β-arr1 and β-arr2 and contribute to the regulation of both local and global conformational dynamics of the two isoforms. In β-arr2, the C-tail restricts the flexibility of activation-related regions, which presumably contributes to the preferential sampling of more inactive-like interdomain rotation angles. The ability of the β-arr2 C-tail to sample the gate loop at the N/C interface as well as the lariat loop on the C-domain may be associated with the emergence of communication paths between the N- and C-domains that occurred at frequencies above 50%, suggesting that C-tail dynamics may contribute more to long-range intramolecular communication within β-arr2.

Importantly, swapping the C-tails between the two isoforms demonstrated that C-tail-encoded dynamic properties can be transferred between β-arr1 and β-arr2. A similar transfer of functional properties has previously been demonstrated for GPCRs upon exchanging their C-terminal tails. For example, swapping the C-tails of the class A β2AR and class B V2R was shown to confer class B-like properties on β2AR, highlighting the broader potential of receptor and arrestin C-tails as determinants of protein-specific functional behavior.

Given the reported involvement of β-arrestin-1 and β-arrestin-2 in lung cancer-associated signaling pathways, the distinct effects of T224N and T268I on C-tail dynamics and interdomain rotation may provide structural insights into how disease-associated mutations modulate arrestin conformational landscapes. Consequently, this raises the possibility that characterizing mutation-specific changes in arrestin dynamics could provide a basis for developing mutation-selective therapeutic strategies, including small molecules that target specific conformational states. However, the functional consequences of these mutation-induced conformational changes for cancer-related signaling and progression remain to be experimentally established.

Overall, considering the growing recognition of arrestins as important therapeutic targets in GPCR pharmacology, our findings provide a framework for understanding and potentially exploiting isoform-specific arrestin dynamics across different cellular environments, which may ultimately facilitate the development of isoform-selective arrestin-targeting strategies.

## Credit author contribution statement

**Zeynep Nur Cinviz**: Writing–original draft, visualization, validation, methodology, investigation, data curation, conceptualization. **Oktay Vosoughi**: methodology, investigation, formal analysis, data curation. **Baris Ethem Suzek**: Writing – review&editing, supervision, conceptualization. **Nurcan Tuncbag:** Review&editing, conceptualization**, Giulia Morra:** Writing – review & editing, analysis, supervision, conceptualization. **Ozge Sensoy**: Writing – review & editing, investigation, supervision, funding acquisition, conceptualization.

## Acknowledgements

This study was funded by the Scientific Research Council of Turkey (TÜBITAK), project number 223Z042. OV is grateful to TÜBİTAK for its support during his undergraduate studies with 2209-A fellowship (Project No:1919B012305989). OS would like Turkish Academy of Sciences Young Investigator Program (TUBA-GEBIP).

