## Supplementary Information for "The C-tail governs isoform-specific local and global conformational dynamics of non-visual arrestins in aqueous and membrane environments"

*corresponding authors: guilia.morra@cnr.it ; osensoy@medipol.edu.tr

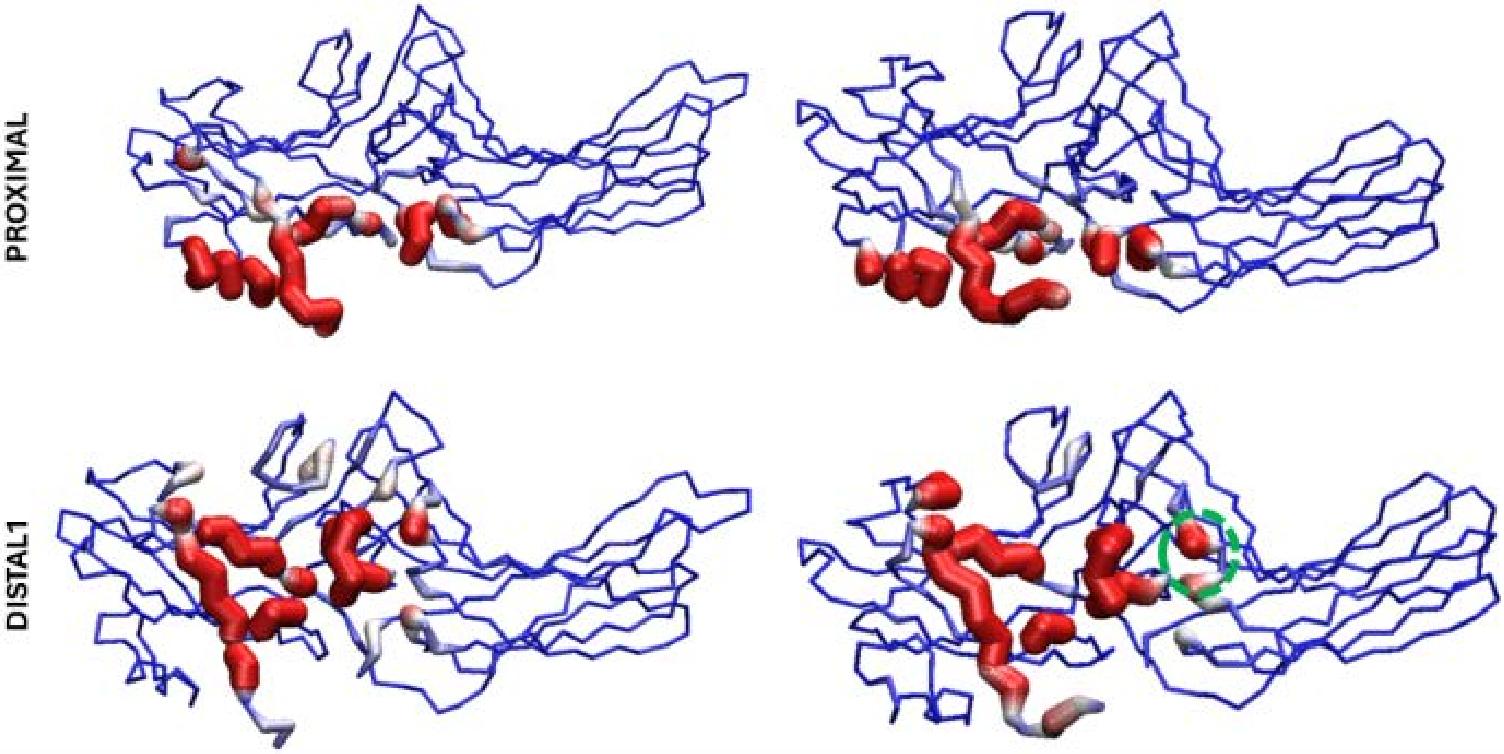


**Fig S1.** Contact numbers of the proximal (top panel) and distal 1 segments (for b-arr1) made with surrounding regions that fall within 6 Å cutoff of the corresponding segment. Regions that display differences between the two isoforms are shown in dashed circle for b-arr1 (left) and b-arr2 (right).

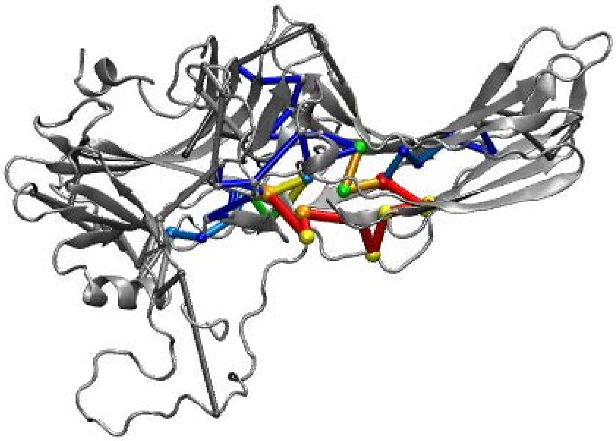

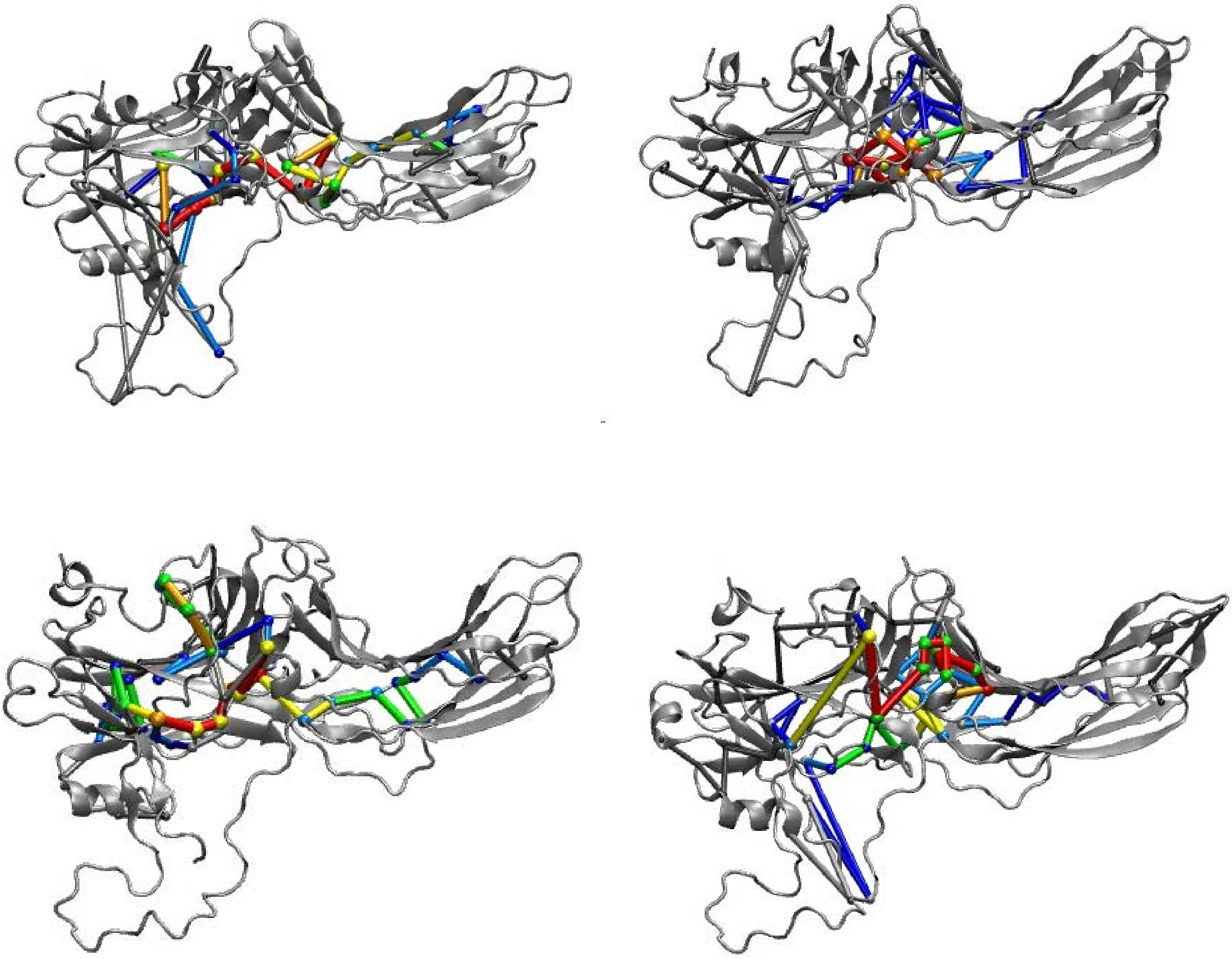

**Figure S2.** Network analysis of basal β-arr1 shown for five independent replicates simulated.

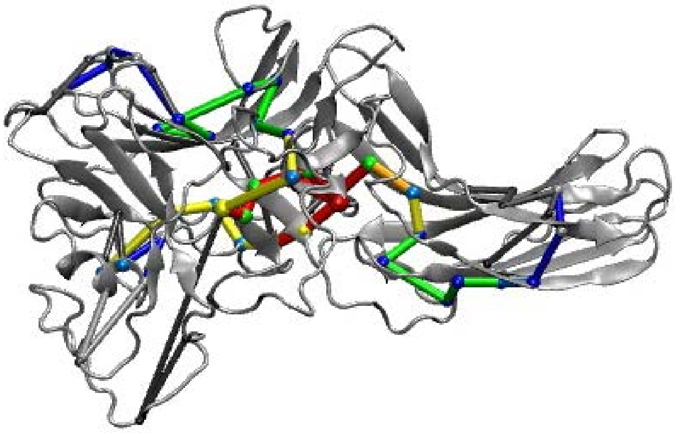

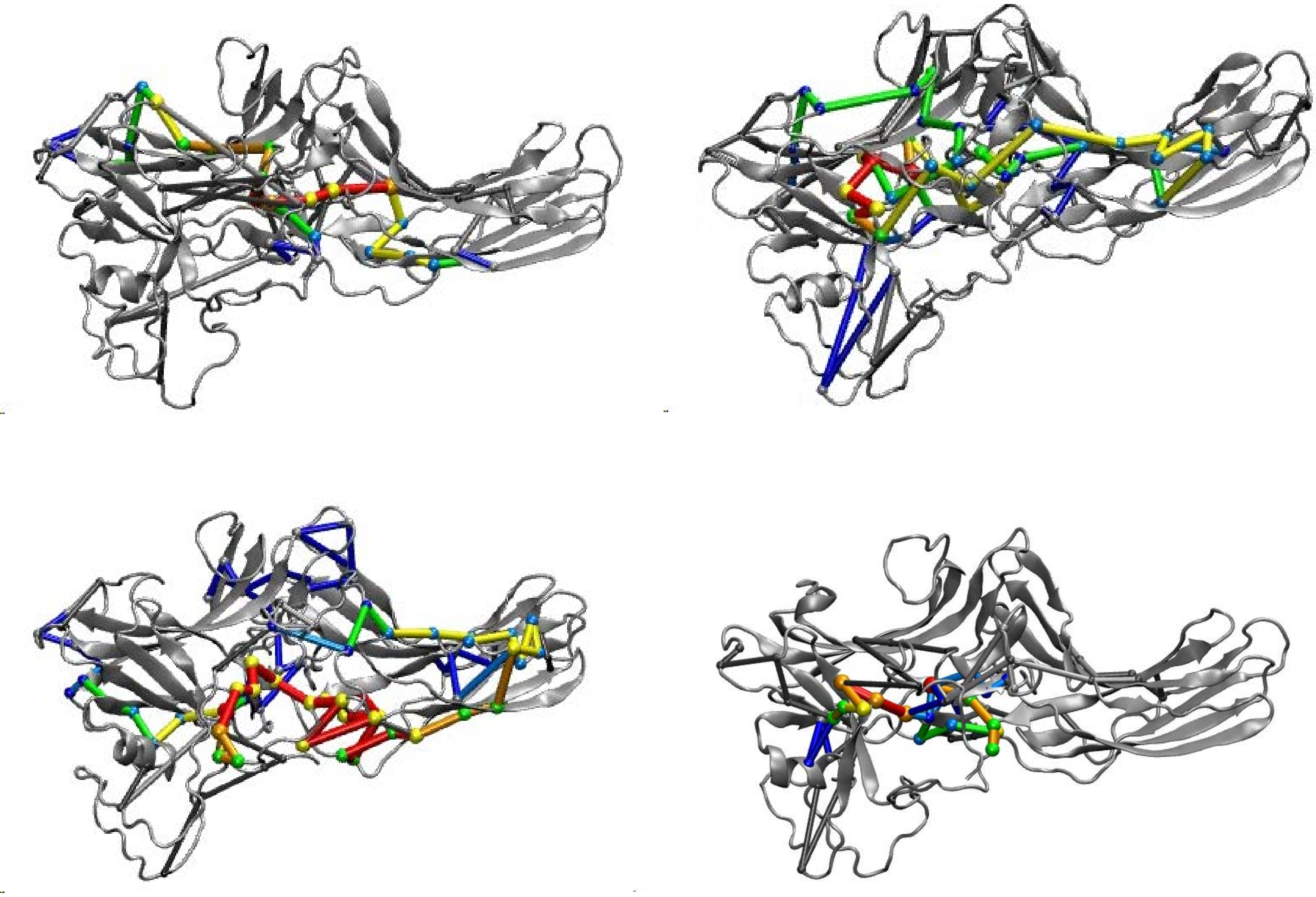

**Figure S3.** Network analysis of basal β-arr2 shown for five independent replicates simulated.

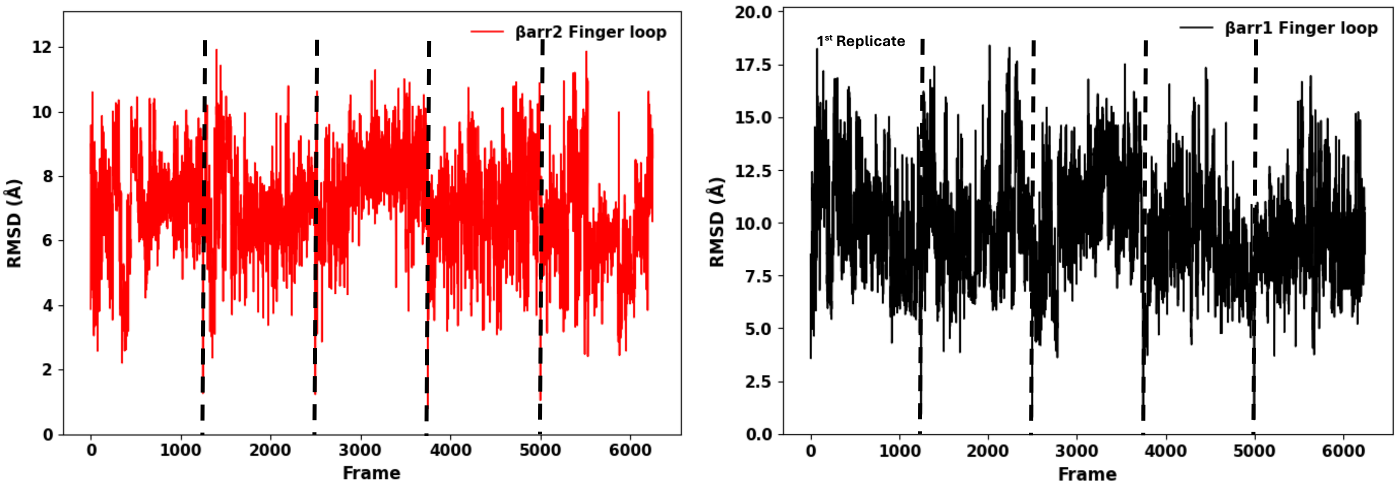

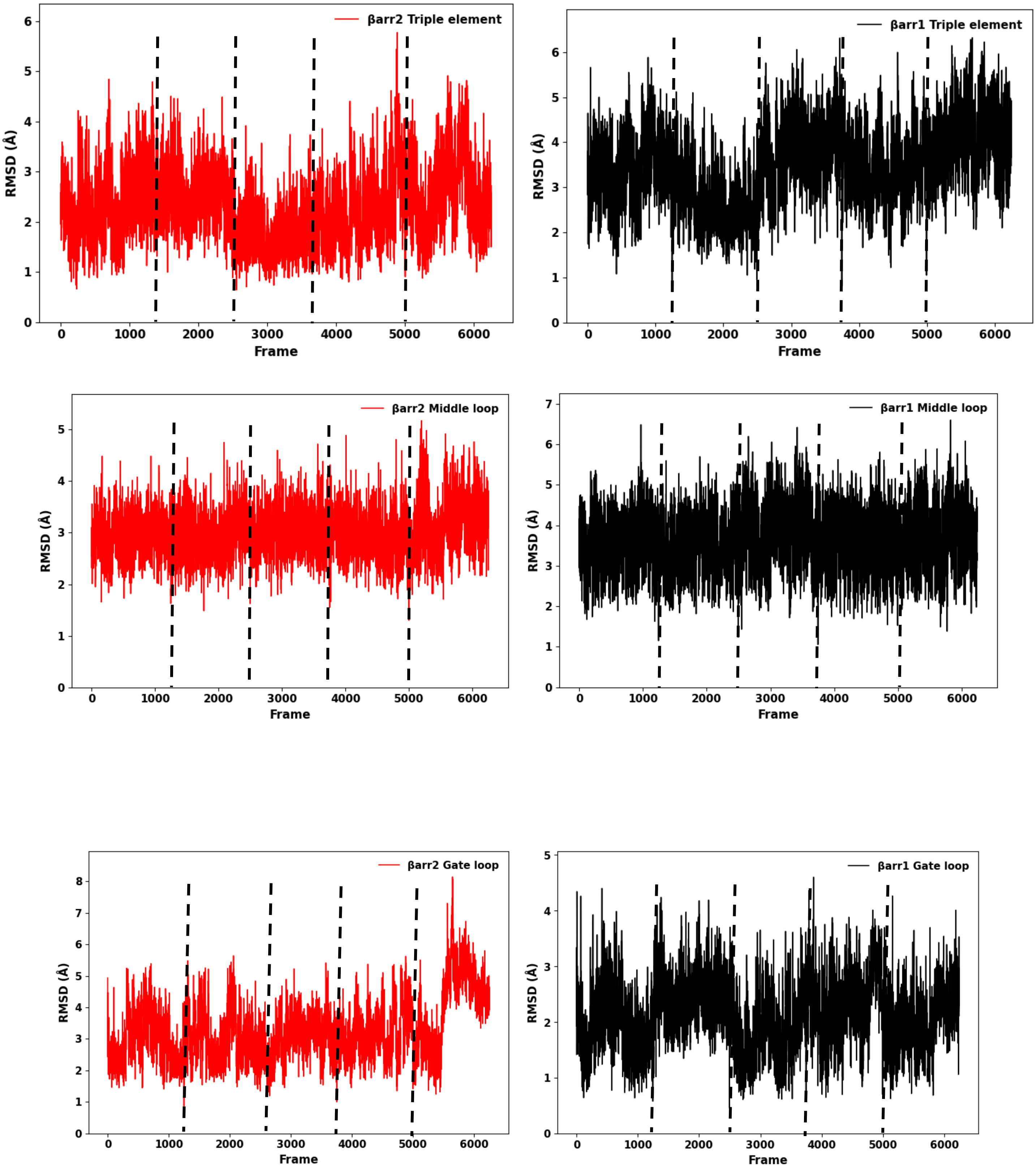


**Figure S4.** RMSD time-line plots for finger loop, middle loop, three element and gate loop for basal β-arr1 and β-arr2.

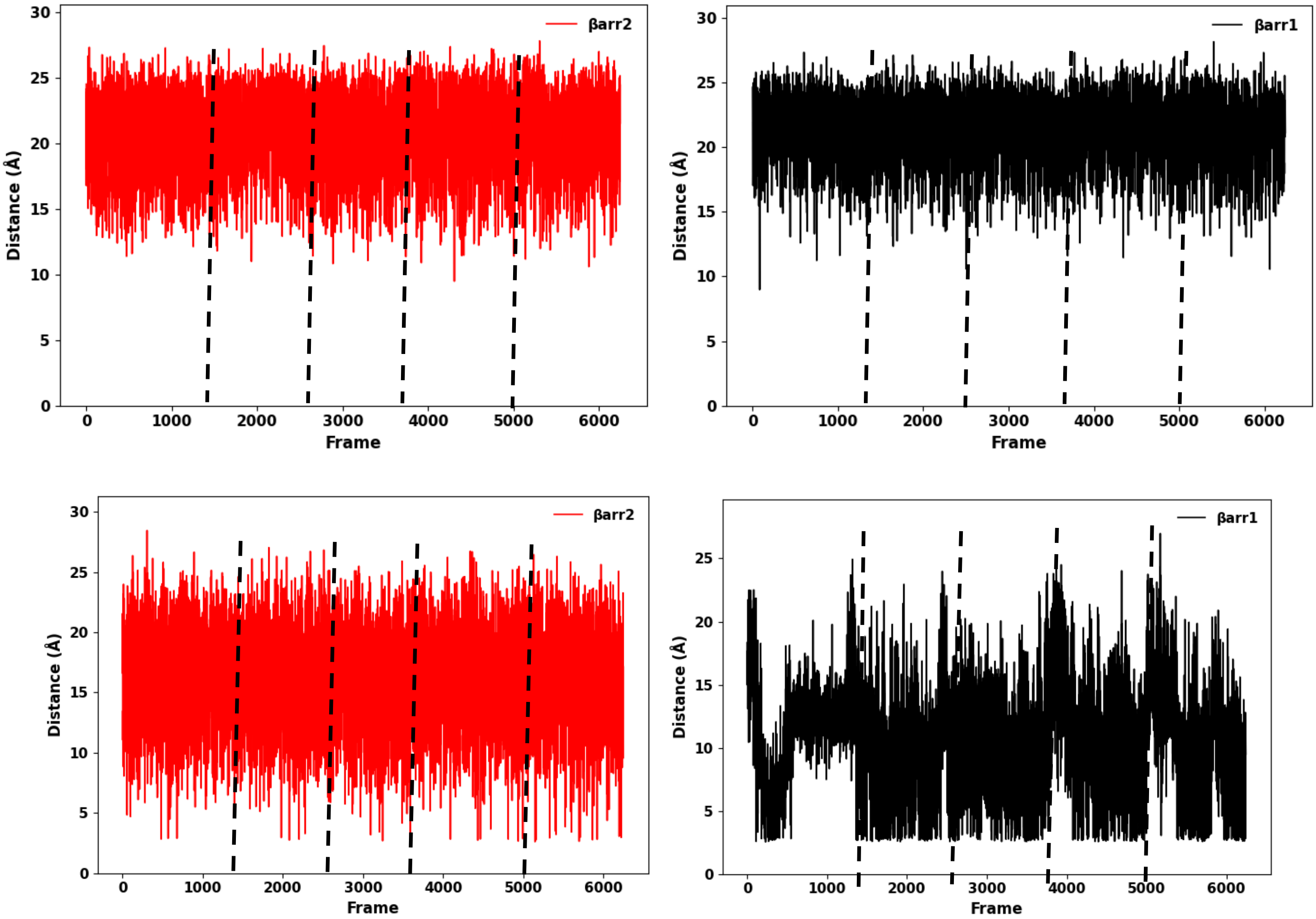

βarr2
Distance (Å)
30
25
20
15
10
5
0
0 1000 2000 3000 4000 5000 6000
Frame
βarr1
Distance (Å)
30
25
20
15
10
5
0
0 1000 2000 3000 4000 5000 6000
Frame
βarr2
Distance (Å)
30
25
20
15
10
5
0
0 1000 2000 3000 4000 5000 6000
Frame
βarr1
Distance (Å)
25
20
15
10
5
0
0 1000 2000 3000 4000 5000 6000
Frame

**Fig S5.** Time-line distance plots for N-edge (K49-E155 in β-arr1, K50-E156 in β-arr2) and C-edge (D194-R331 in b-arr1, and D195-R332 in b-arr2) pertaining to basal βarr1 and βarr2. Data coming from different replicates are divided by dashed lines.

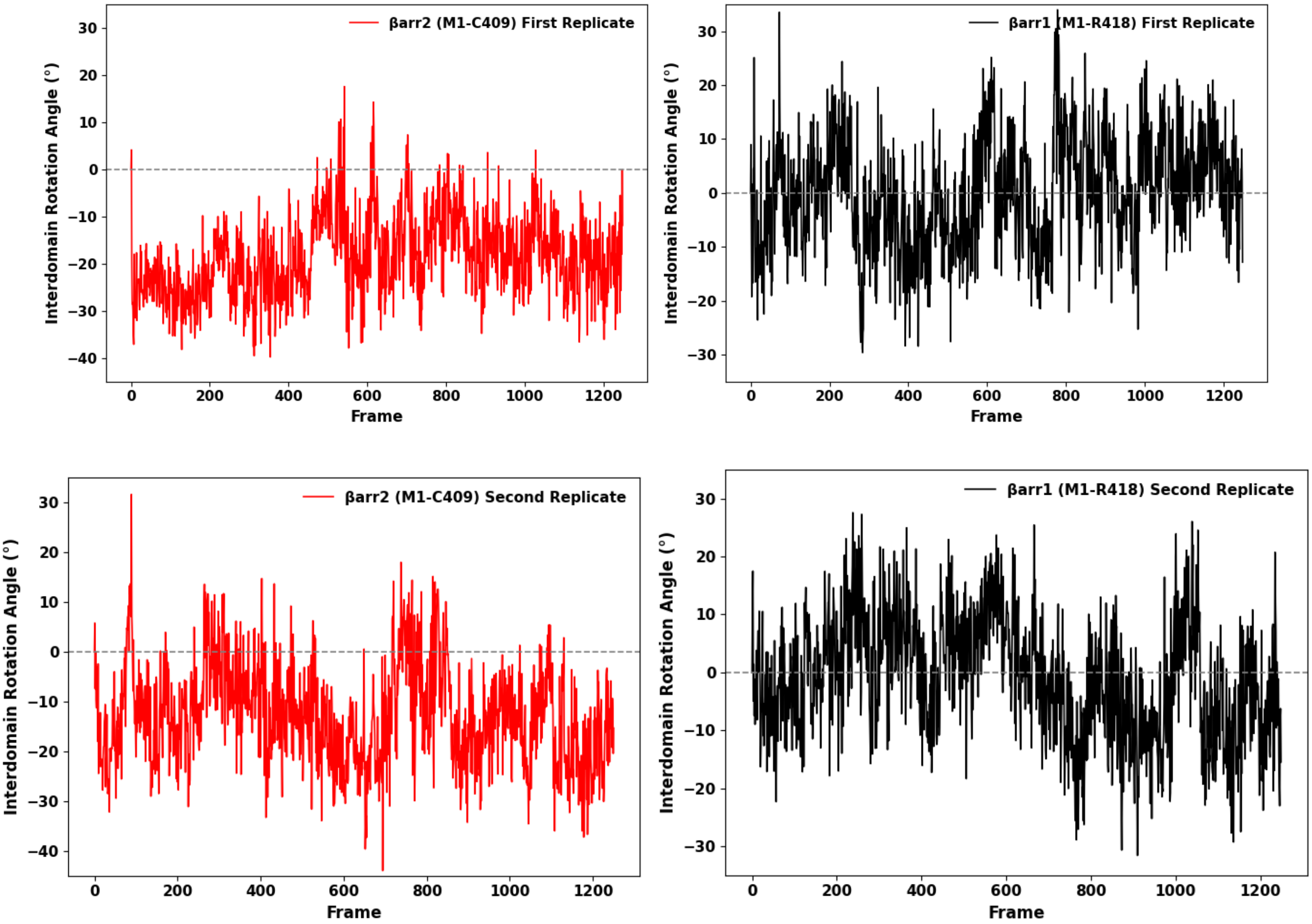

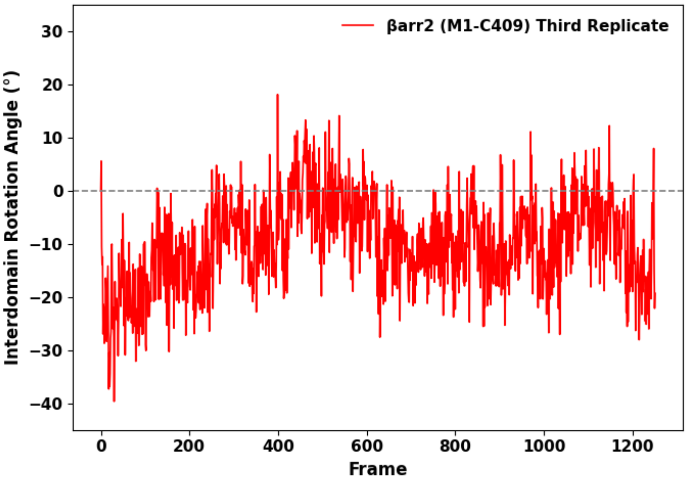

βarr2 (M1-C409) Third Replicate
Interdomain Rotation Angle (°)
30
20
10
0
−10
−20
−30
−40
0 200 400 600 800 1000 1200
Frame


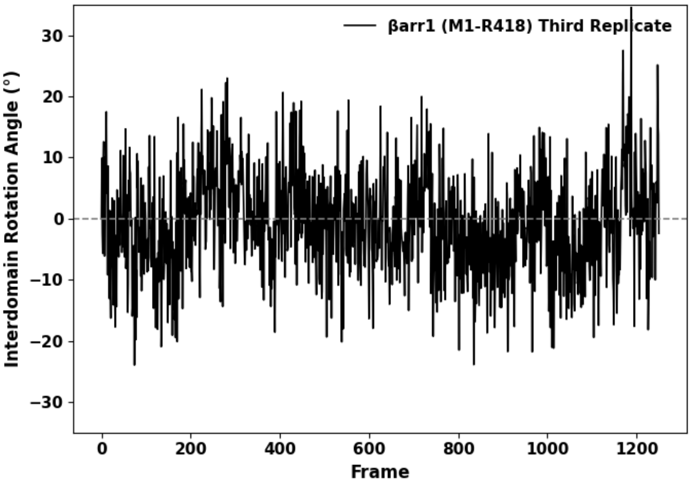

βarr1 (M1-R418) Third Replicate
Interdomain Rotation Angle (°)
30
20
10
0
−10
−20
−30
0 200 400 600 800 1000 1200
Frame


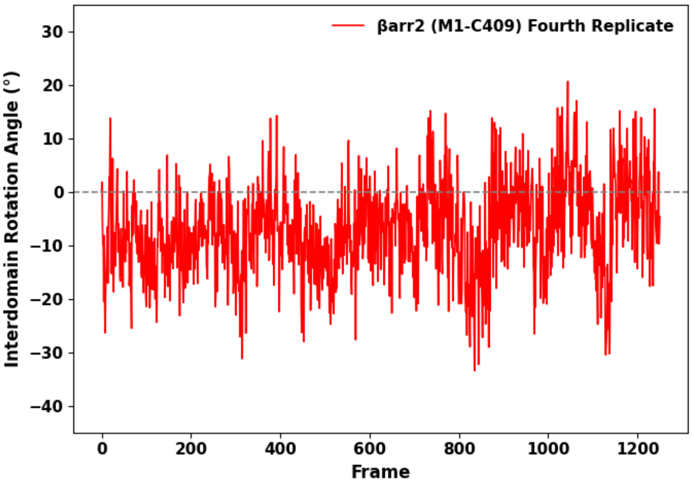

βarr2 (M1-C409) Fourth Replicate
Interdomain Rotation Angle (°)
30
20
10
0
−10
−20
−30
−40
0 200 400 600 800 1000 1200
Frame


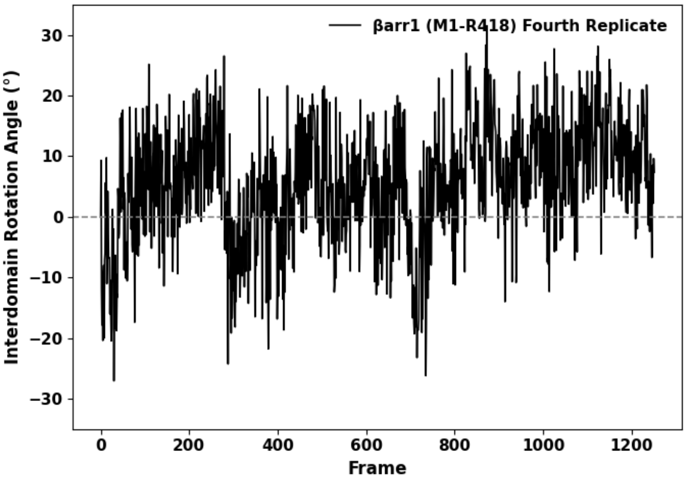

βarr1 (M1-R418) Fourth Replicate
Interdomain Rotation Angle (°)
30
20
10
0
−10
−20
−30
0 200 400 600 800 1000 1200
Frame


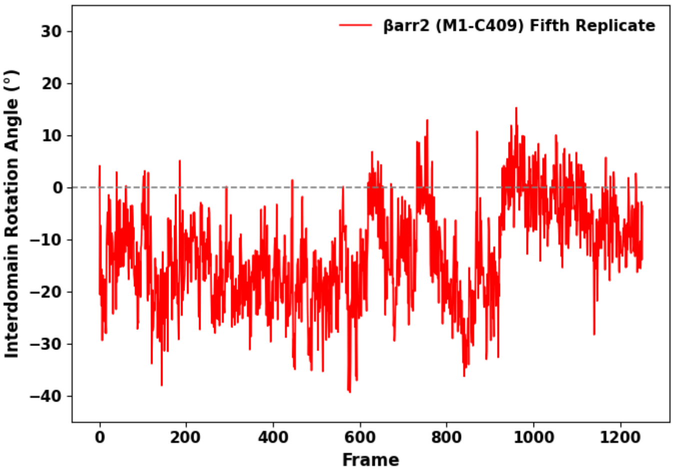

βarr2 (M1-C409) Fifth Replicate
Interdomain Rotation Angle (°)
30
20
10
0
−10
−20
−30
−40
0 200 400 600 800 1000 1200
Frame


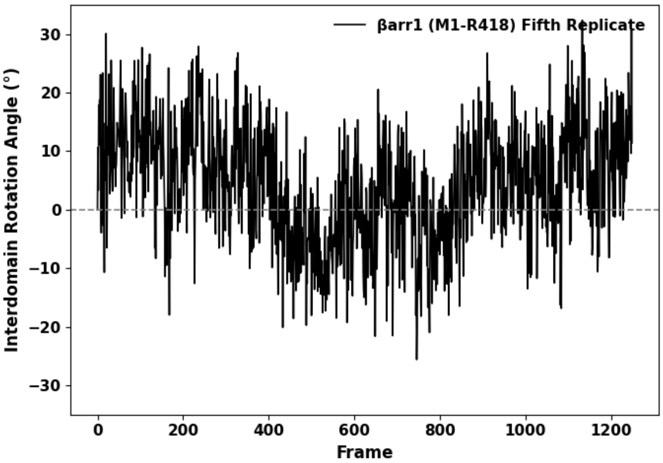

βarr1 (M1-R418) Fifth Replicate
Interdomain Rotation Angle (°)
30
20
10
0
−10
−20
−30
0 200 400 600 800 1000 1200
Frame

**Fig S6.** Time-line distance plots for interdomain rotation angles obtained from trajectories pertaining to basal β-arr1 and β-arr2.

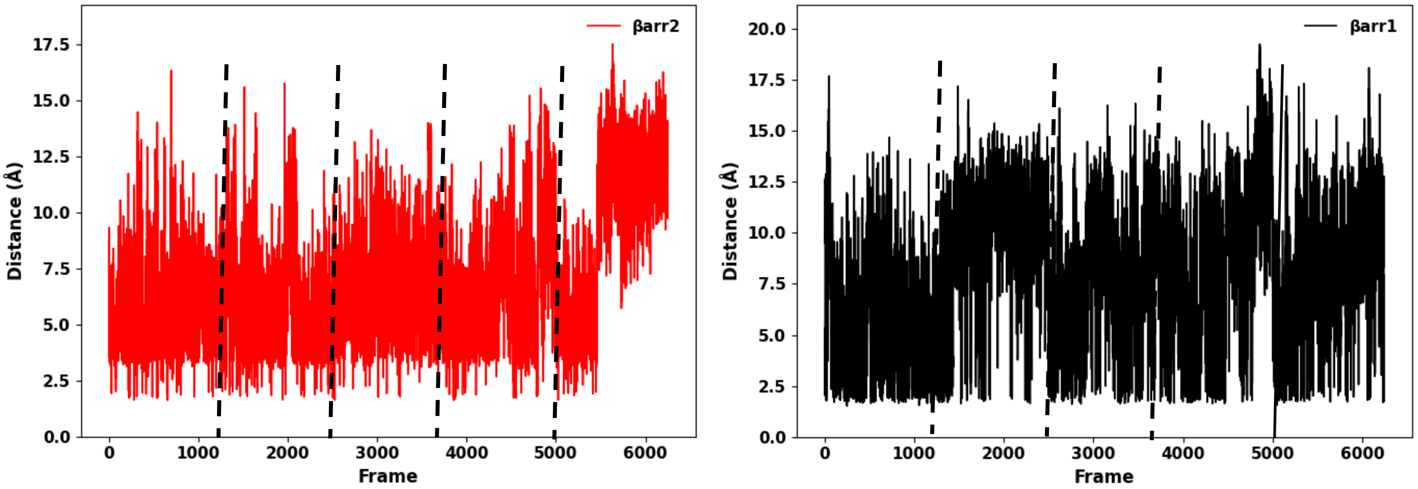


**Fig S7.** Time-line distance plots for gate-loop and polar core in β-arr1 and β-arr2. Data coming from different replicates are divided by dashed lines

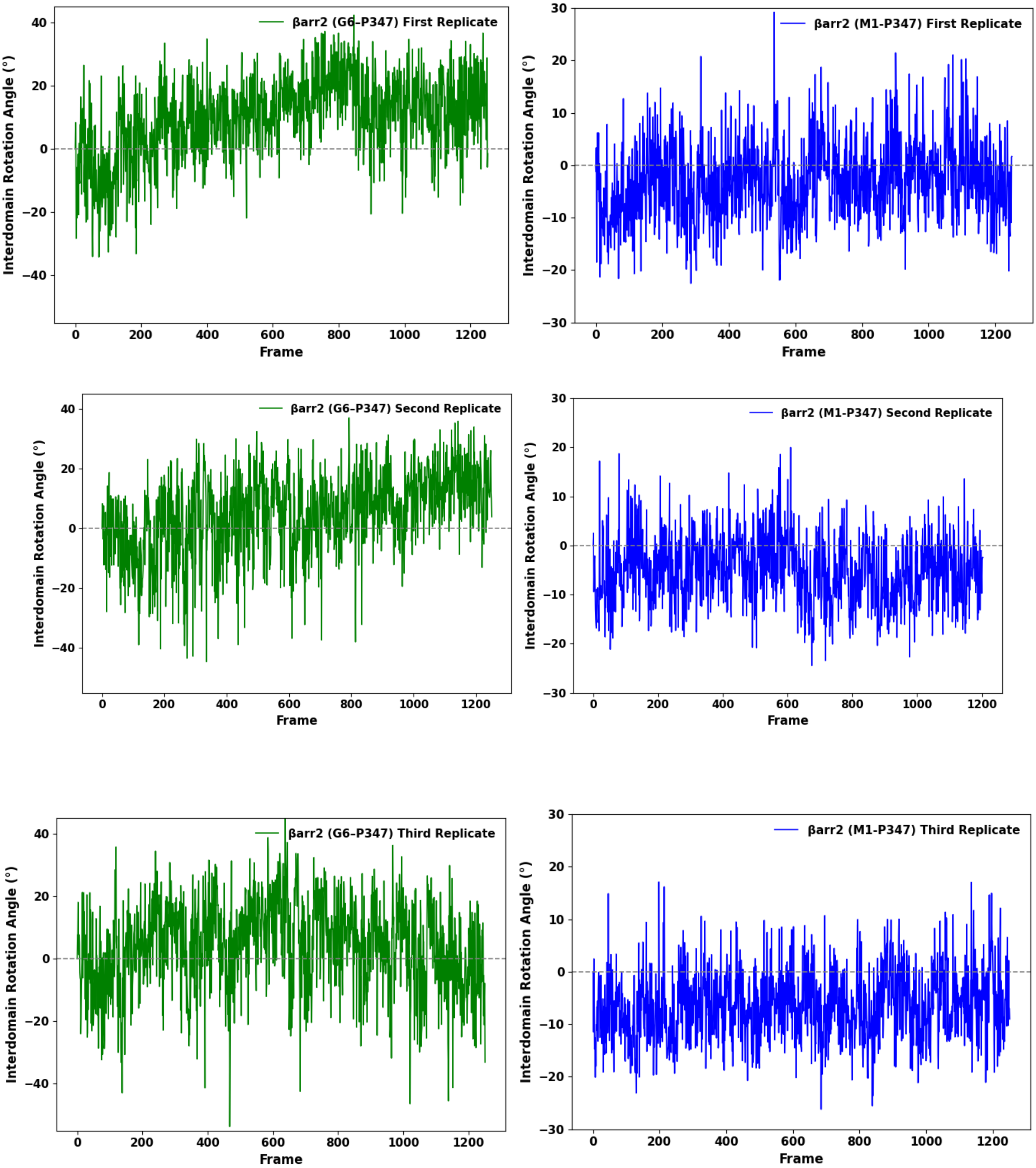


**Fig S8.** Time-line interdomain rotation plots for β-arr2 (M1-P347), (G6-P347). Data coming from different replicates are divided by dashed lines

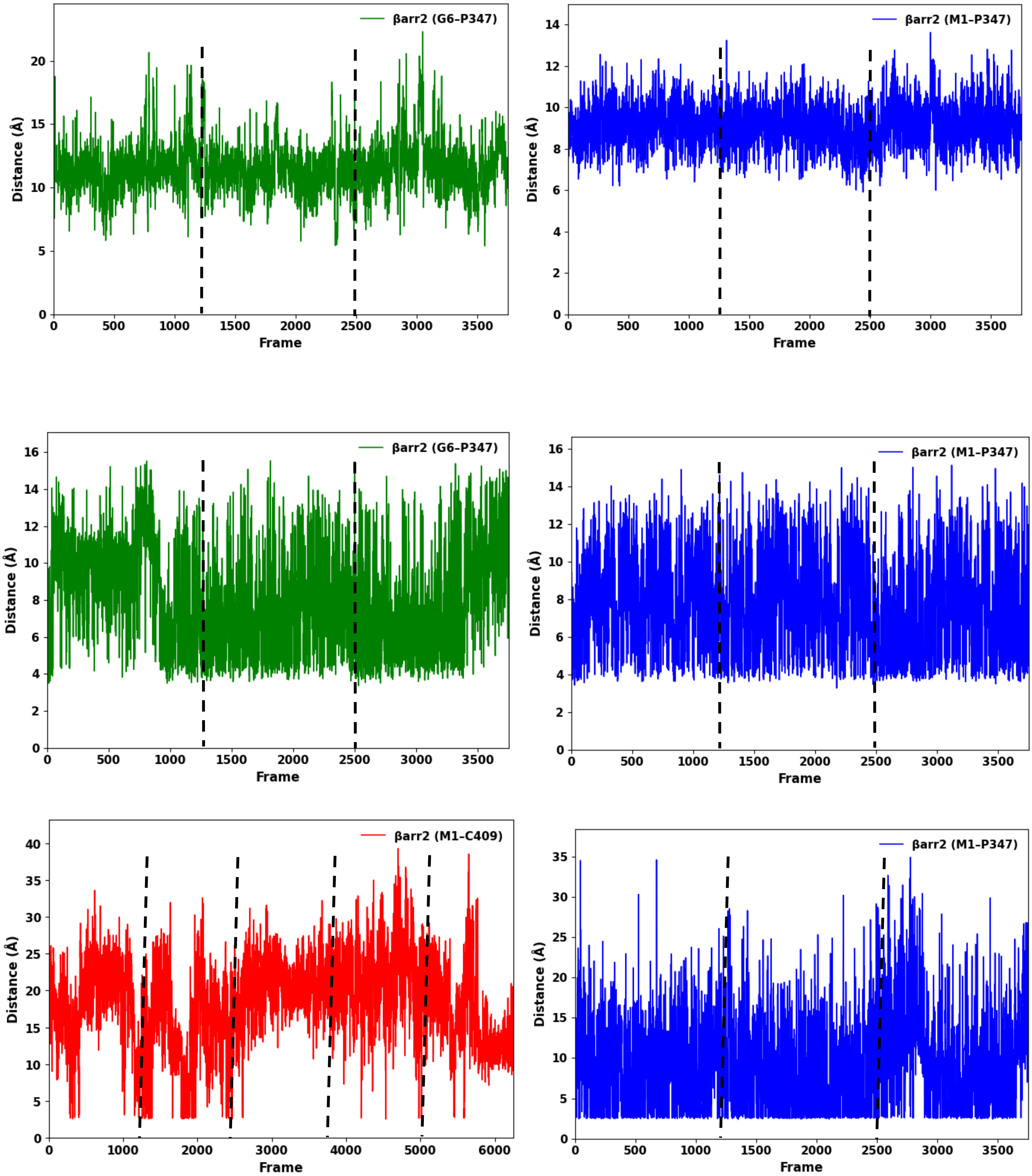


**Fig S9.** Time-line distance plots pertaining to N terminus/ gate loop, polar core/gate loop and finger loop/ C loop in β-arr2 (M1-P347, M1-C409 and G6-P347). Data coming from different replicates are divided by dashed lines

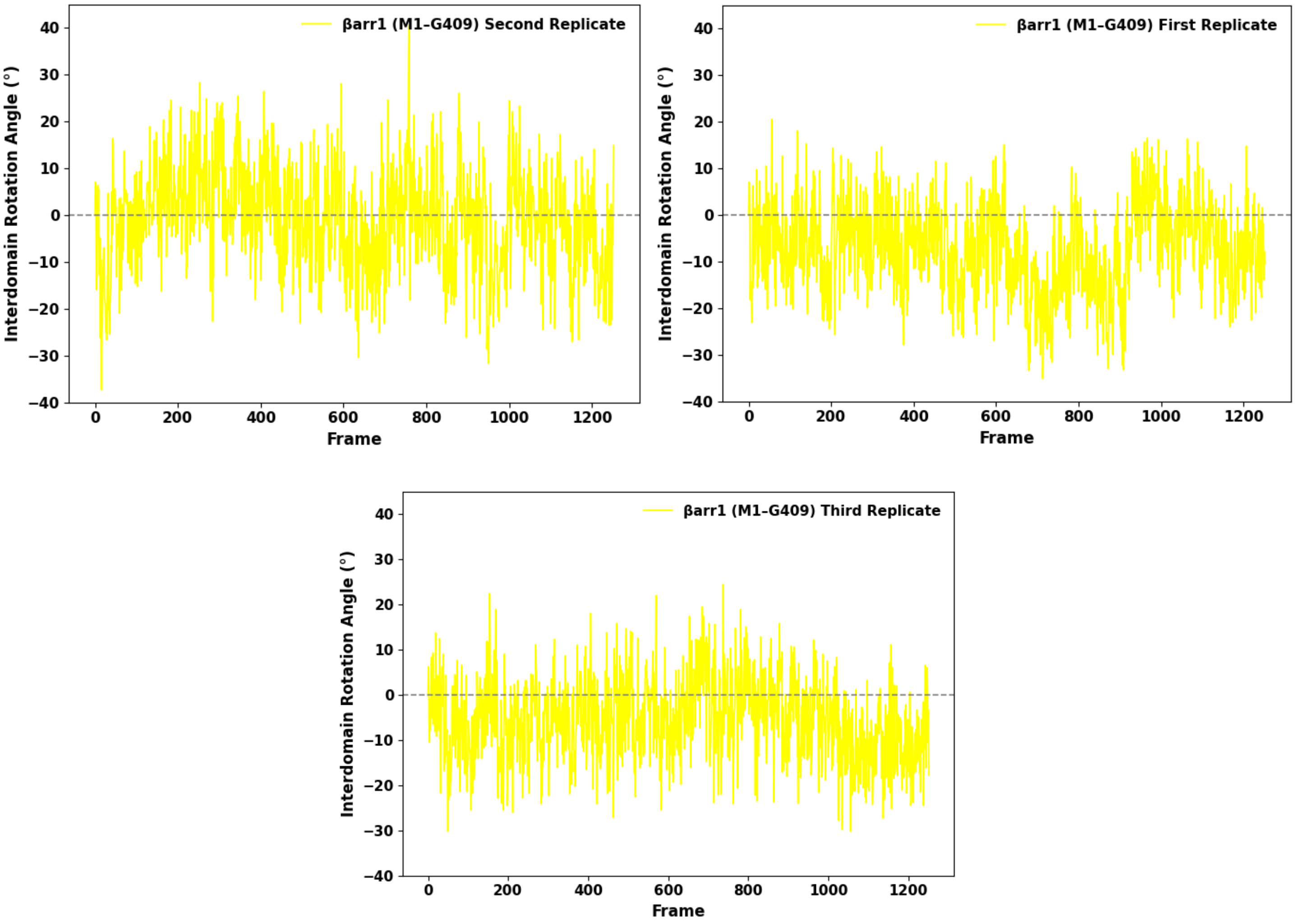


**Fig S10.** Time-line interdomain rotation plots for β-arr1 (M1-C409)

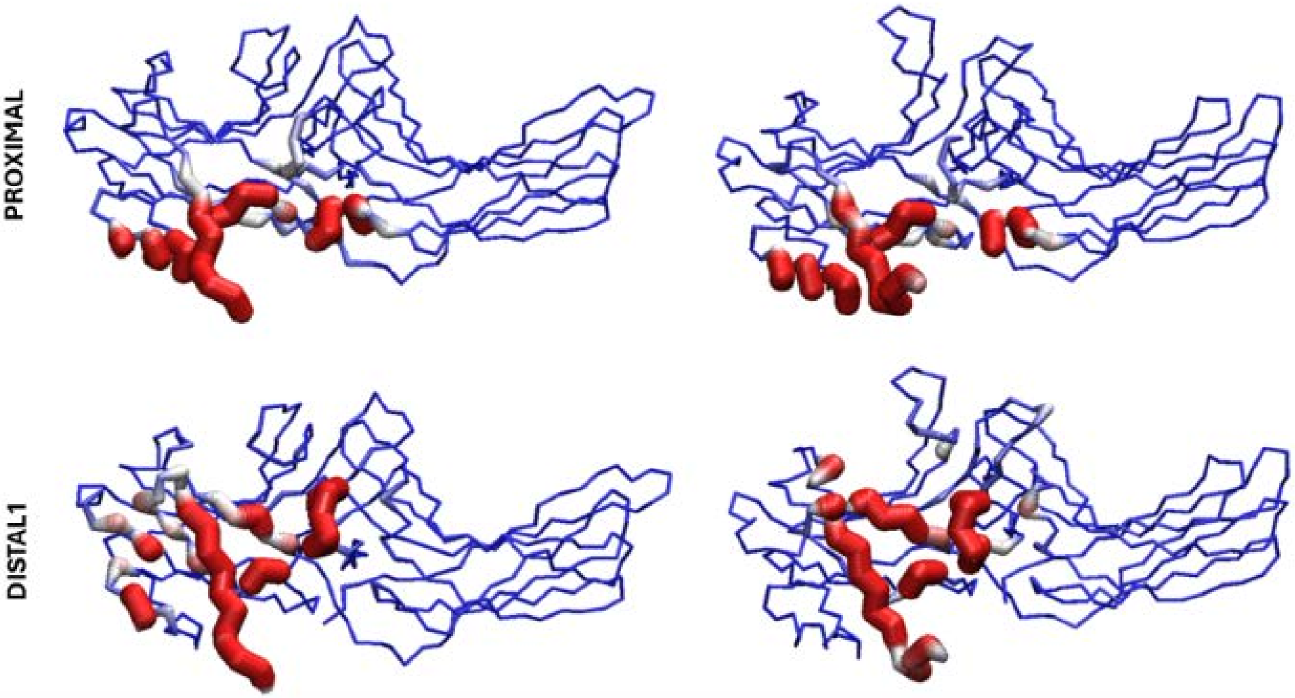

**Figure S11.** Contact numbers of the proximal (top panel) and distal 1 made with surrounding regions that fall within 6 Å cutoff of the corresponding segment circle for b-arr1-swap (left) and b-arr2-swap (right).

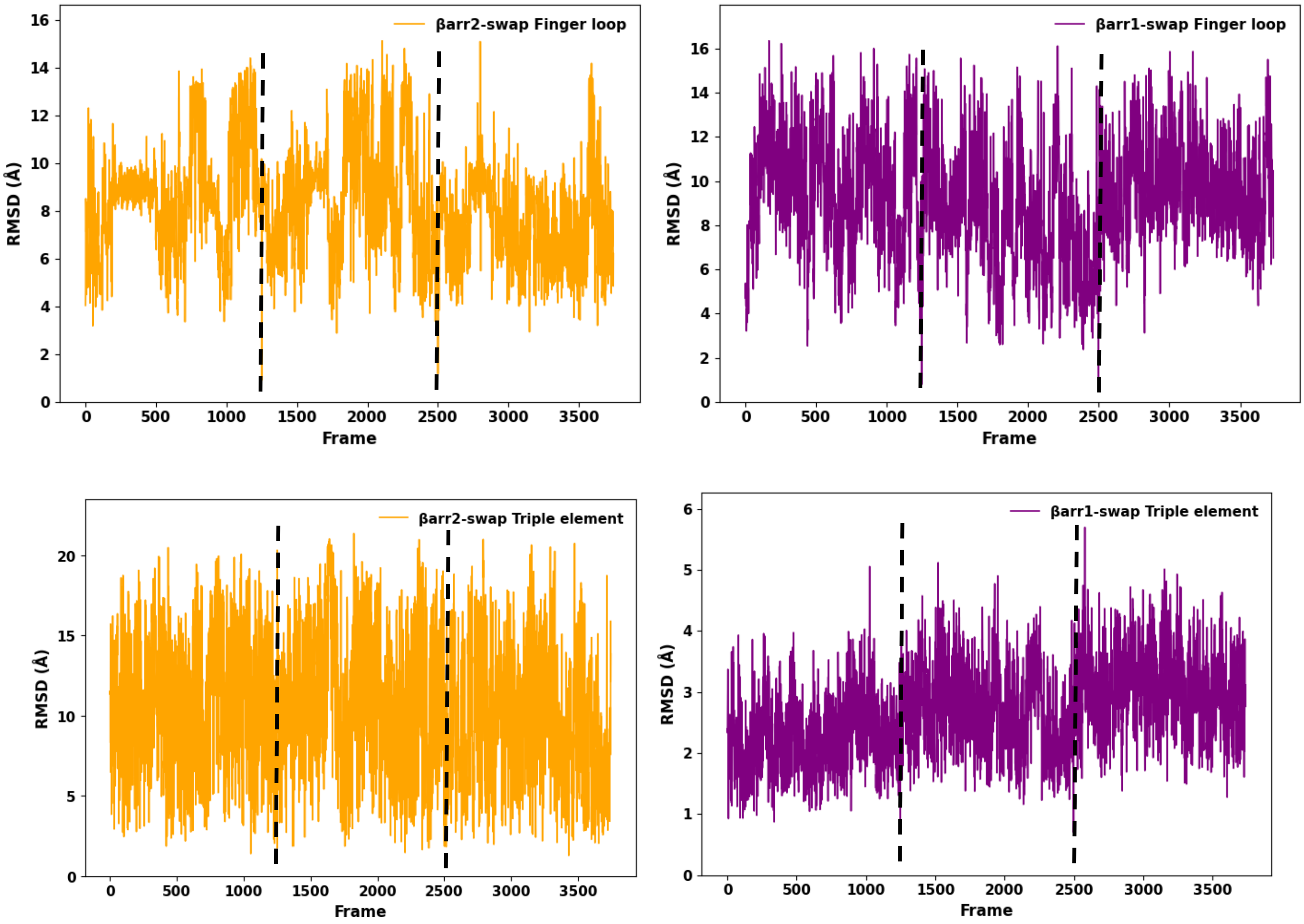

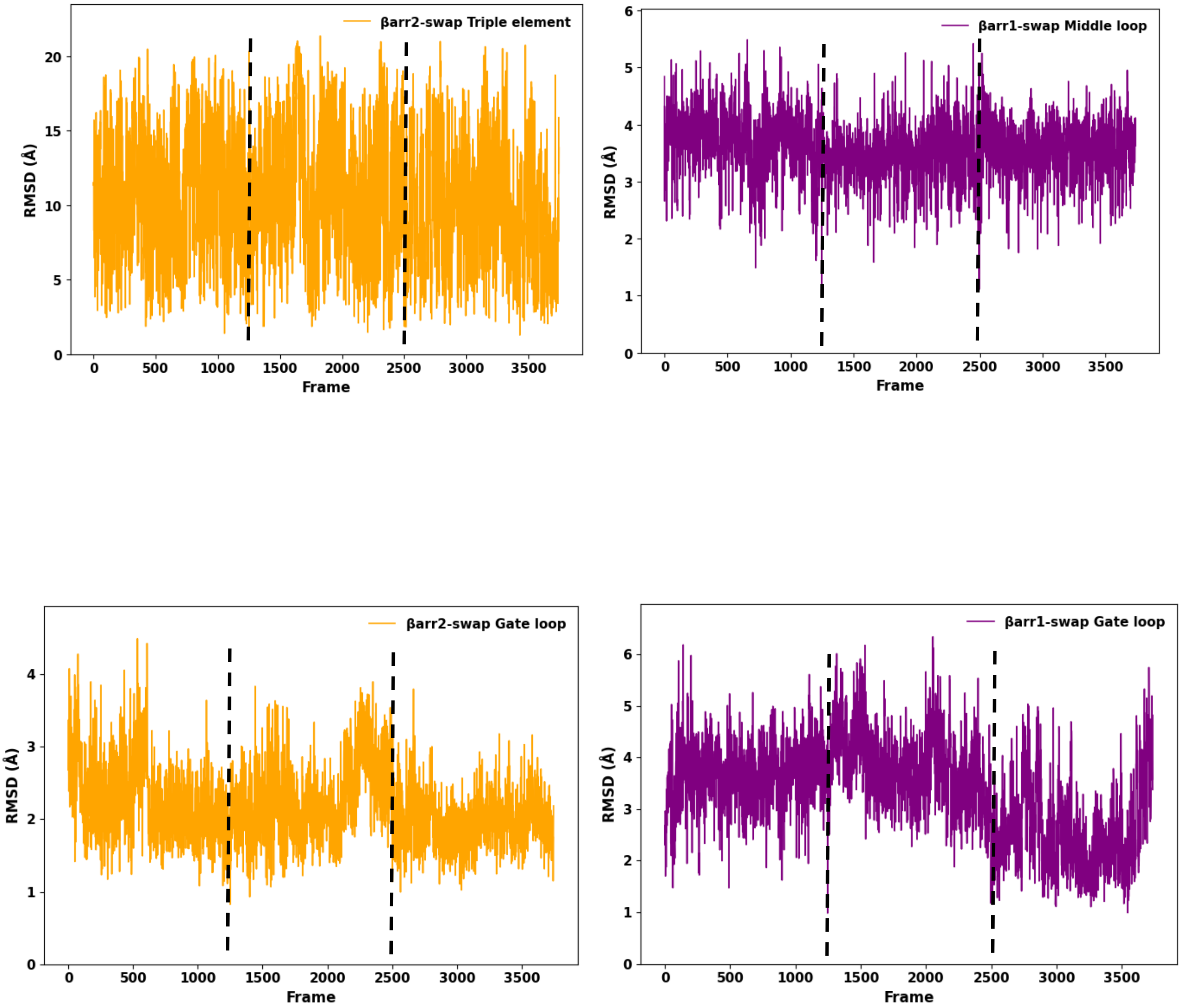


**Fig S12.** RMSD time-line plots for finger loop, middle loop, three element and gate loop for β-arr1-swap and and β-arr2-swap.

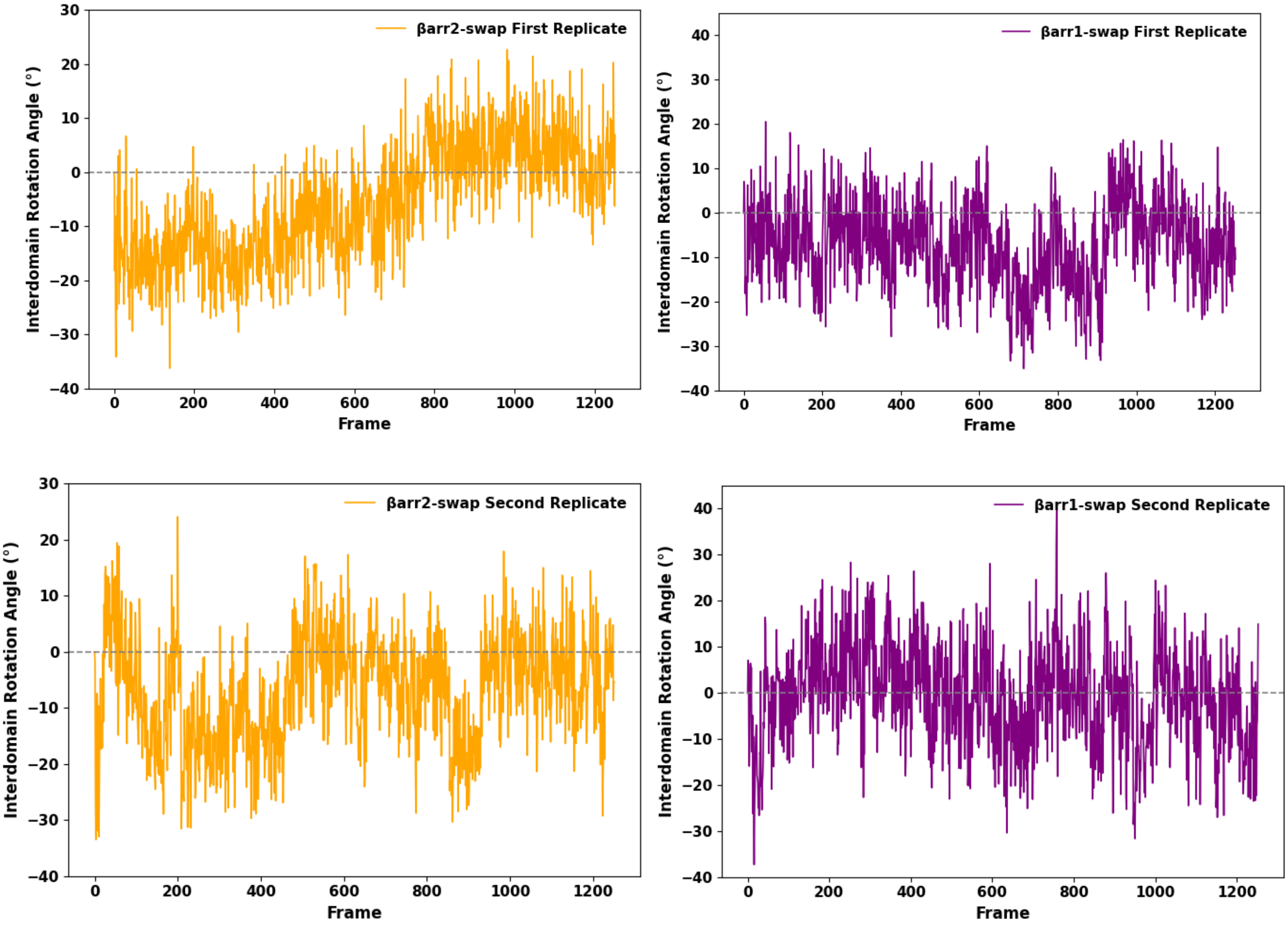

βarr2-swap First Replicate
Interdomain Rotation Angle (°)
30
20
10
0
−10
−20
−30
−40
0 200 400 600 800 1000 1200
Frame
βarr1-swap First Replicate
Interdomain Rotation Angle (°)
40
30
20
10
0
−10
−20
−30
−40
0 200 400 600 800 1000 1200
Frame
βarr2-swap Second Replicate
Interdomain Rotation Angle (°)
30
20
10
0
−10
−20
−30
−40
0 200 400 600 800 1000 1200
Frame
βarr1-swap Second Replicate
Interdomain Rotation Angle (°)
40
30
20
10
0
−10
−20
−30
−40
0 200 400 600 800 1000 1200
Frame

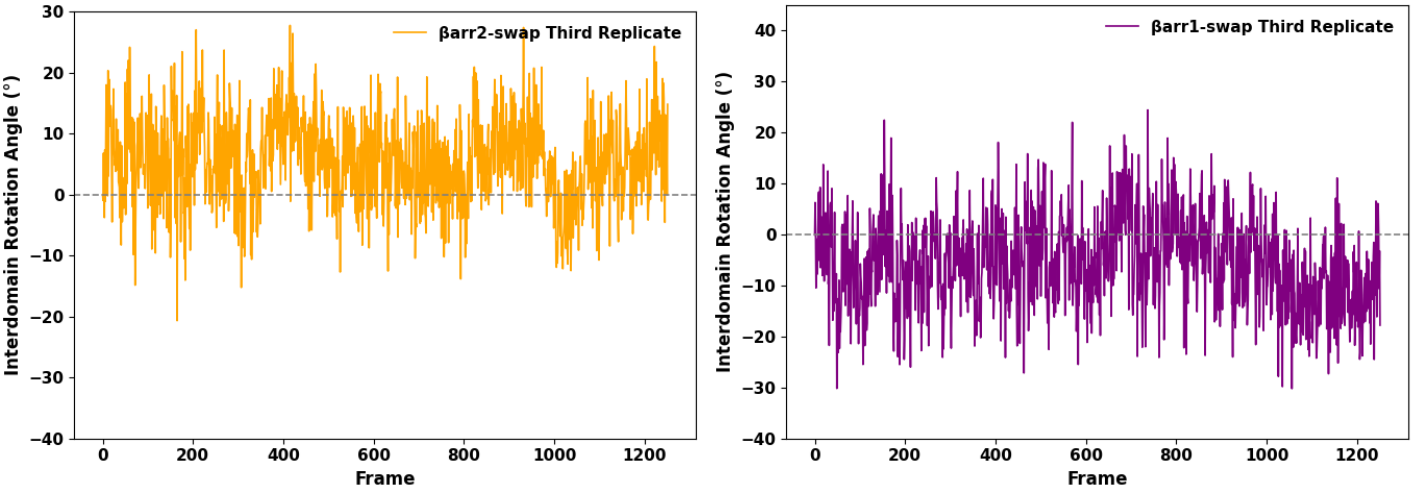


**Fig S13.** Time-line plots for interdomain rotation angles pertaining to β-arr1-swap and β-arr2-swap.

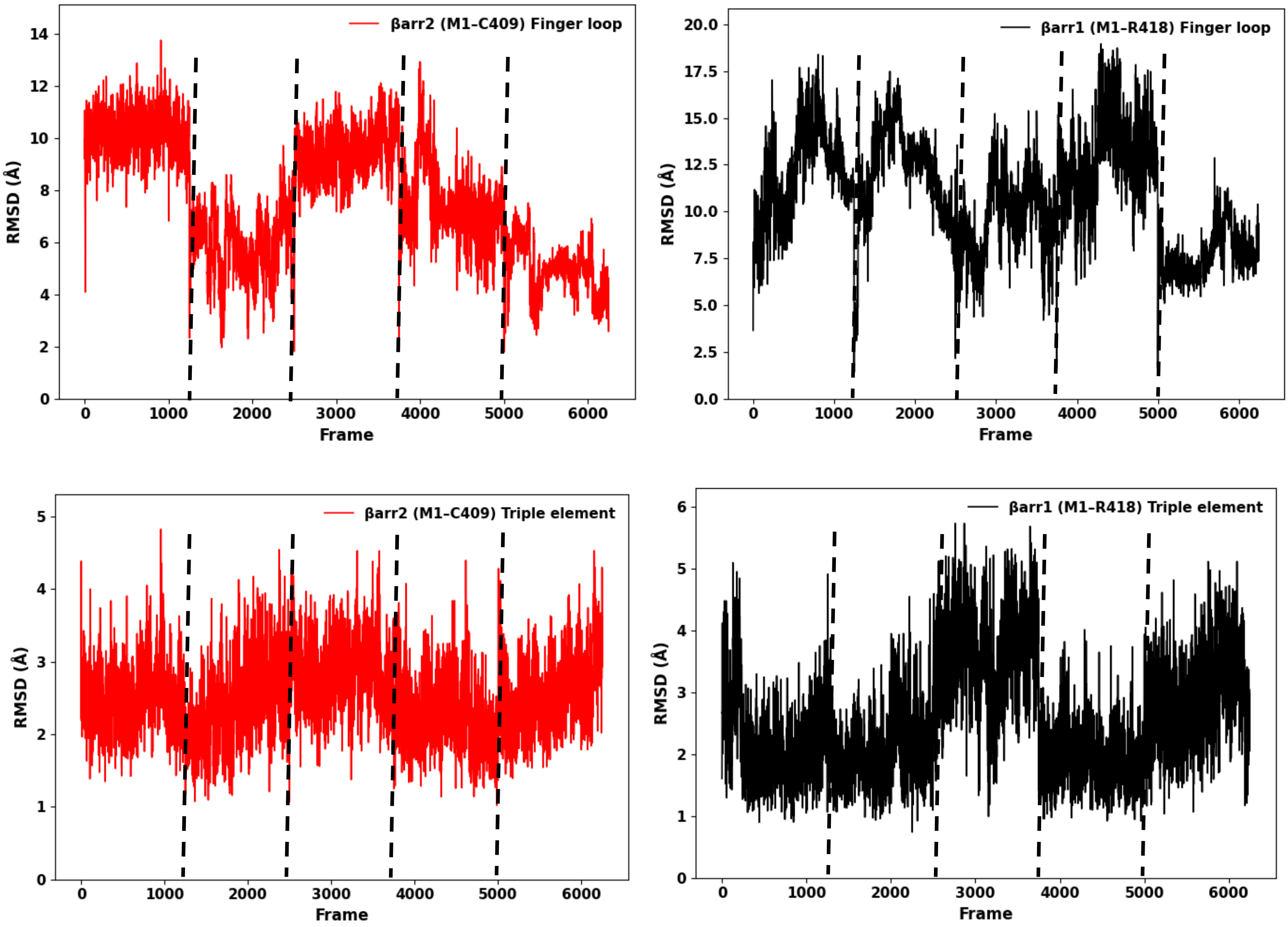

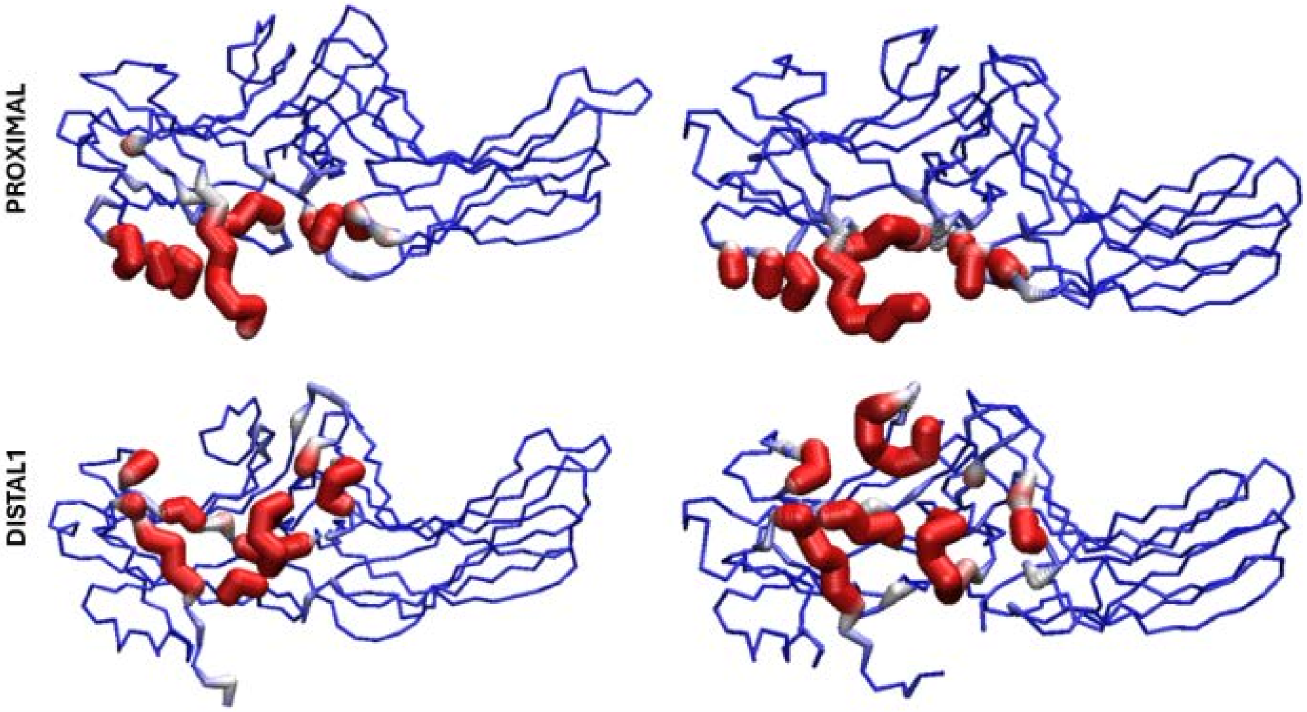


**Figure S14.** Contact numbers of the proximal and distal1 made with surrounding regions that fall within 6 Å cutoff of the corresponding segment for b-arr1 (left) and b-arr2 (right) in the membrane.

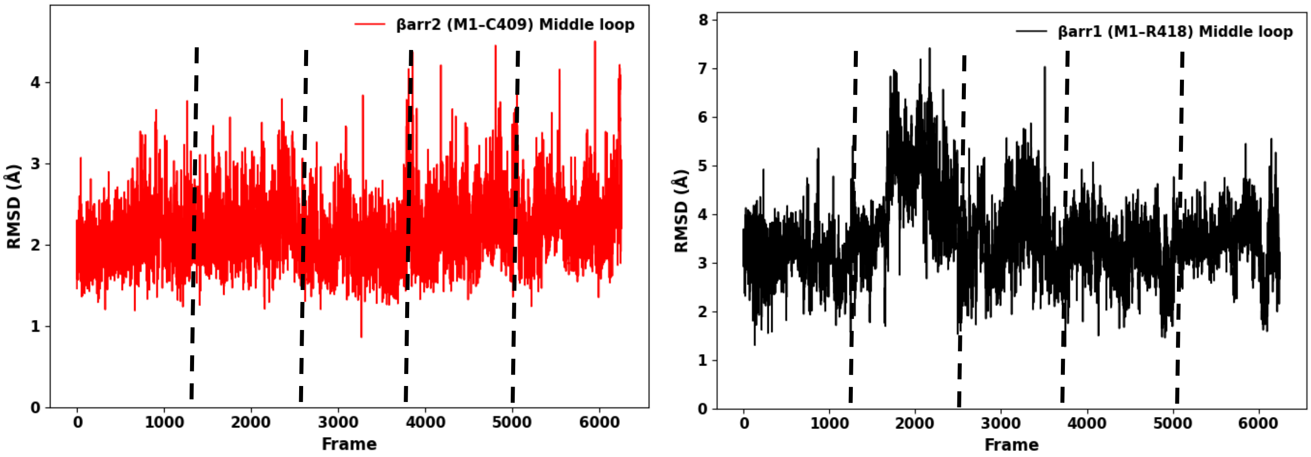

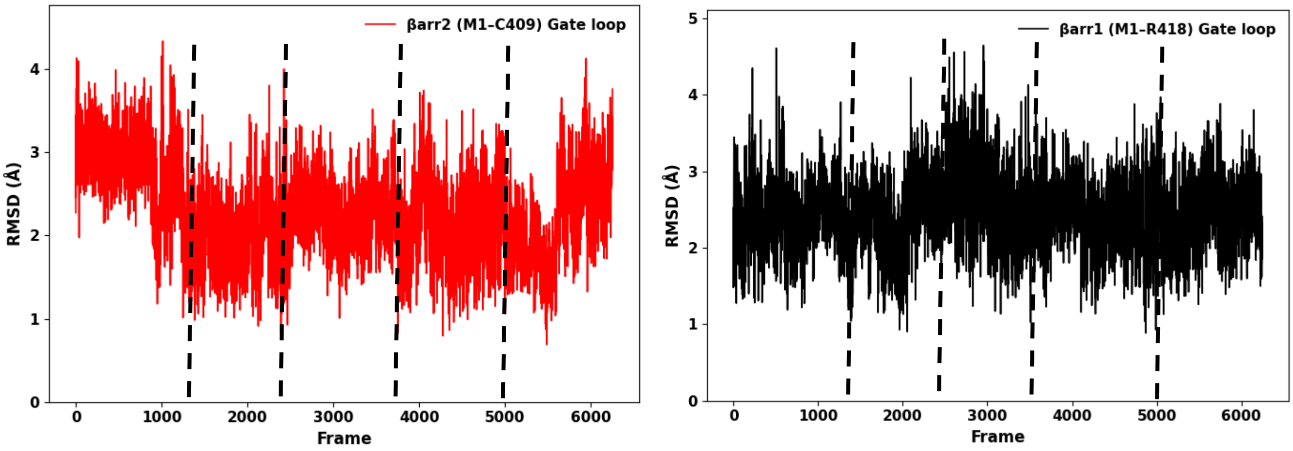


**Fig S15.** Time-line plots for interdomain rotation angles pertaining to β-arr1 and β-arr2 at membrane.

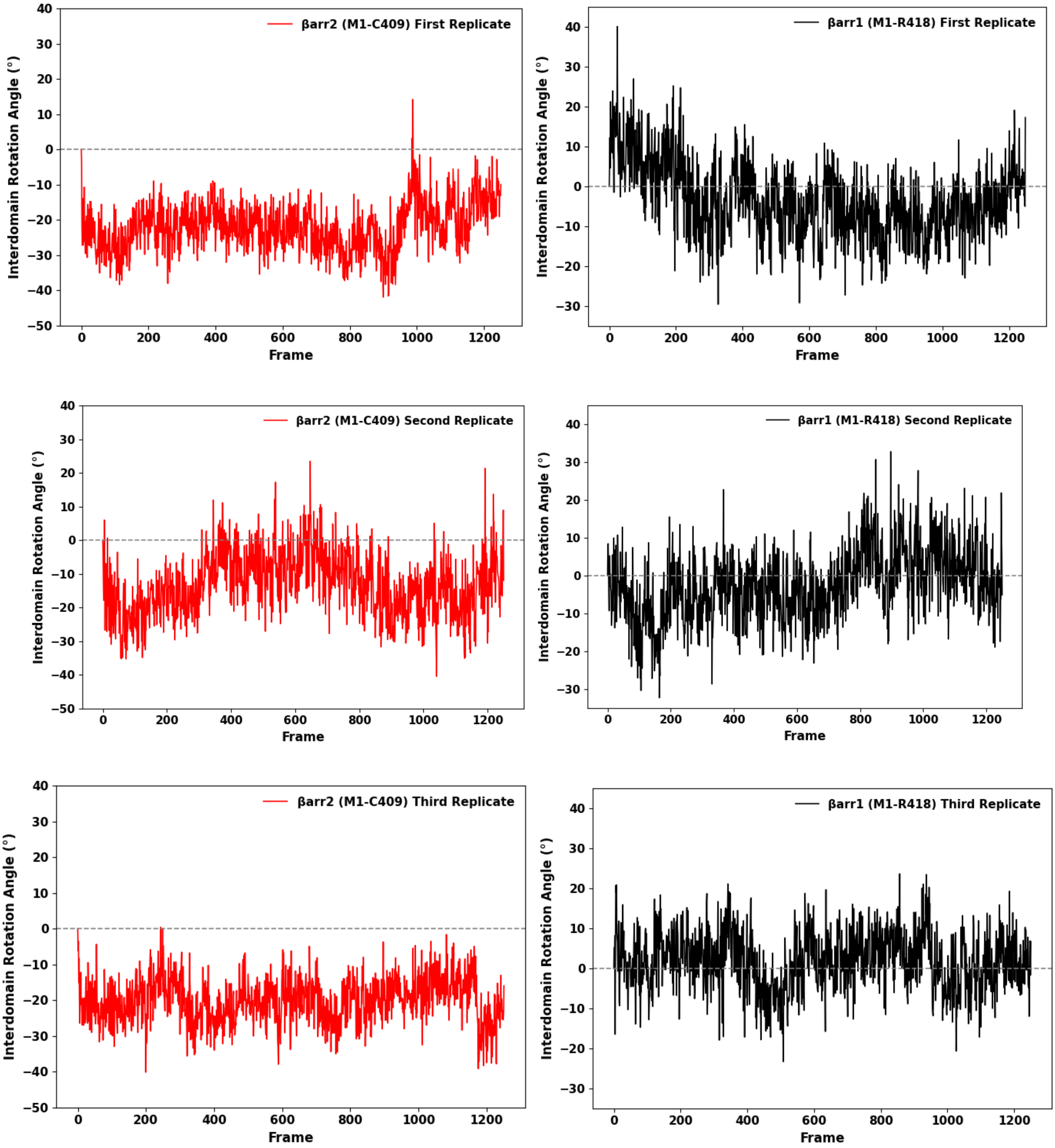

βarr2 (M1-C409) First Replicate
Interdomain Rotation Angle (°)
40
30
20
10
0
−10
−20
−30
−40
−50
0 200 400 600 800 1000 1200
Frame
βarr1 (M1-R418) First Replicate
Interdomain Rotation Angle (°)
40
30
20
10
0
−10
−20
−30
0 200 400 600 800 1000 1200
Frame
βarr2 (M1-C409) Second Replicate
Interdomain Rotation Angle (°)
40
30
20
10
0
−10
−20
−30
−40
−50
0 200 400 600 800 1000 1200
Frame
βarr1 (M1-R418) Second Replicate
Interdomain Rotation Angle (°)
40
30
20
10
0
−10
−20
−30
0 200 400 600 800 1000 1200
Frame
βarr2 (M1-C409) Third Replicate
Interdomain Rotation Angle (°)
40
30
20
10
0
−10
−20
−30
−40
−50
0 200 400 600 800 1000 1200
Frame
βarr1 (M1-R418) Third Replicate
Interdomain Rotation Angle (°)
40
30
20
10
0
−10
−20
−30
0 200 400 600 800 1000 1200
Frame

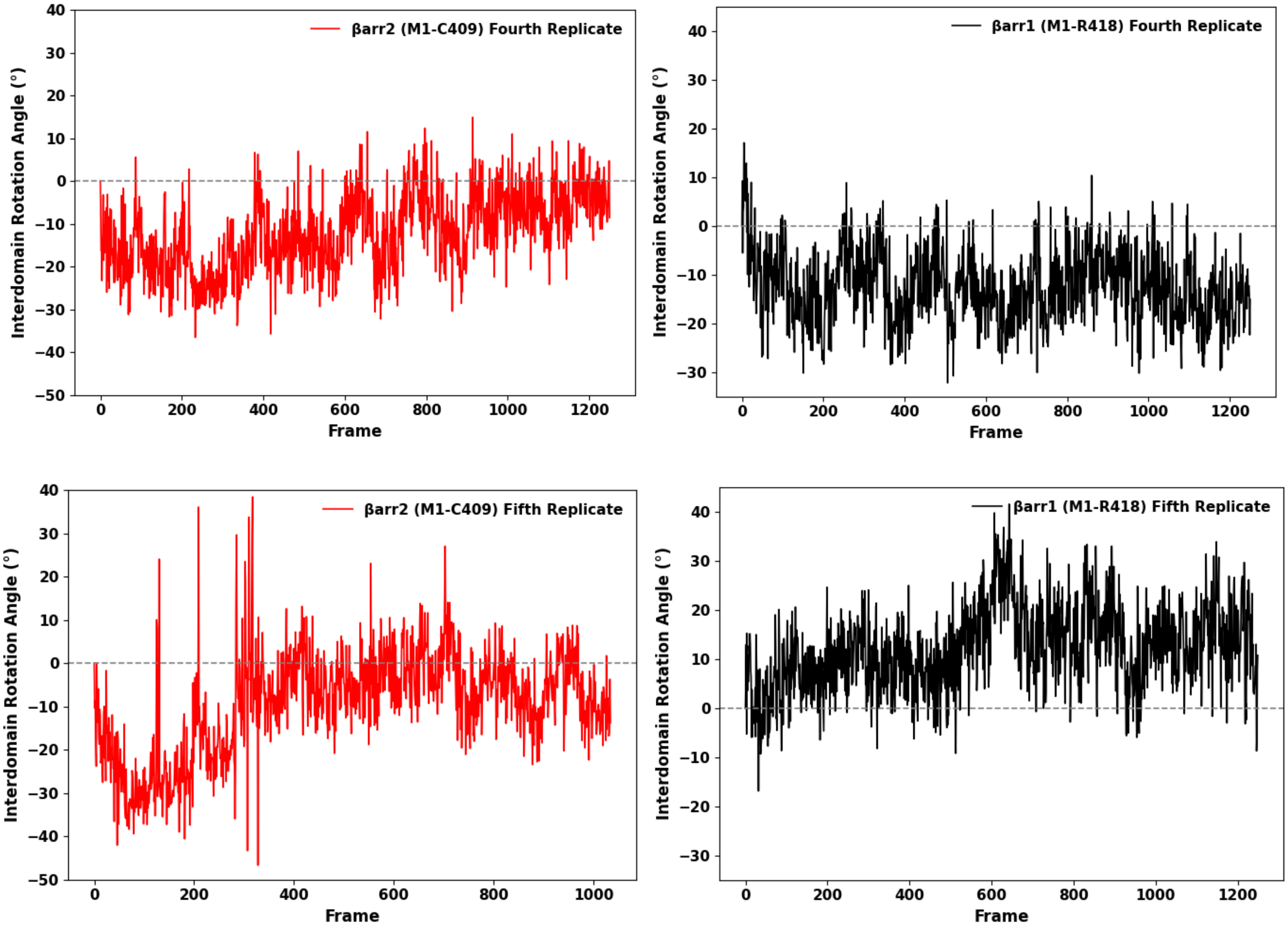


**Fig S16.** Time-line plots for interdomain rotation angles pertaining to β-arr1 and β-arr2 at membrane.

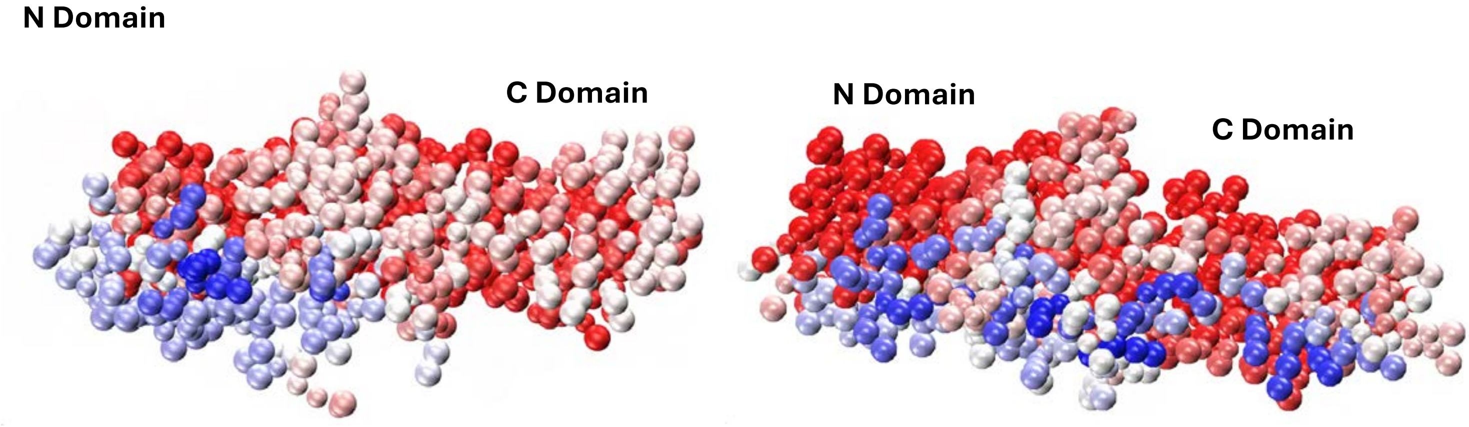


**Fig S17.** C) Spatial distribution of PIP2 contacts shown on the 3D surface of βarr1 (M1-P354) and βarr2 (M1-P347). Red corresponds to regions with no PIP2 contacts, whereas blue corresponds to regions frequently contacted by PIP2 molecules.

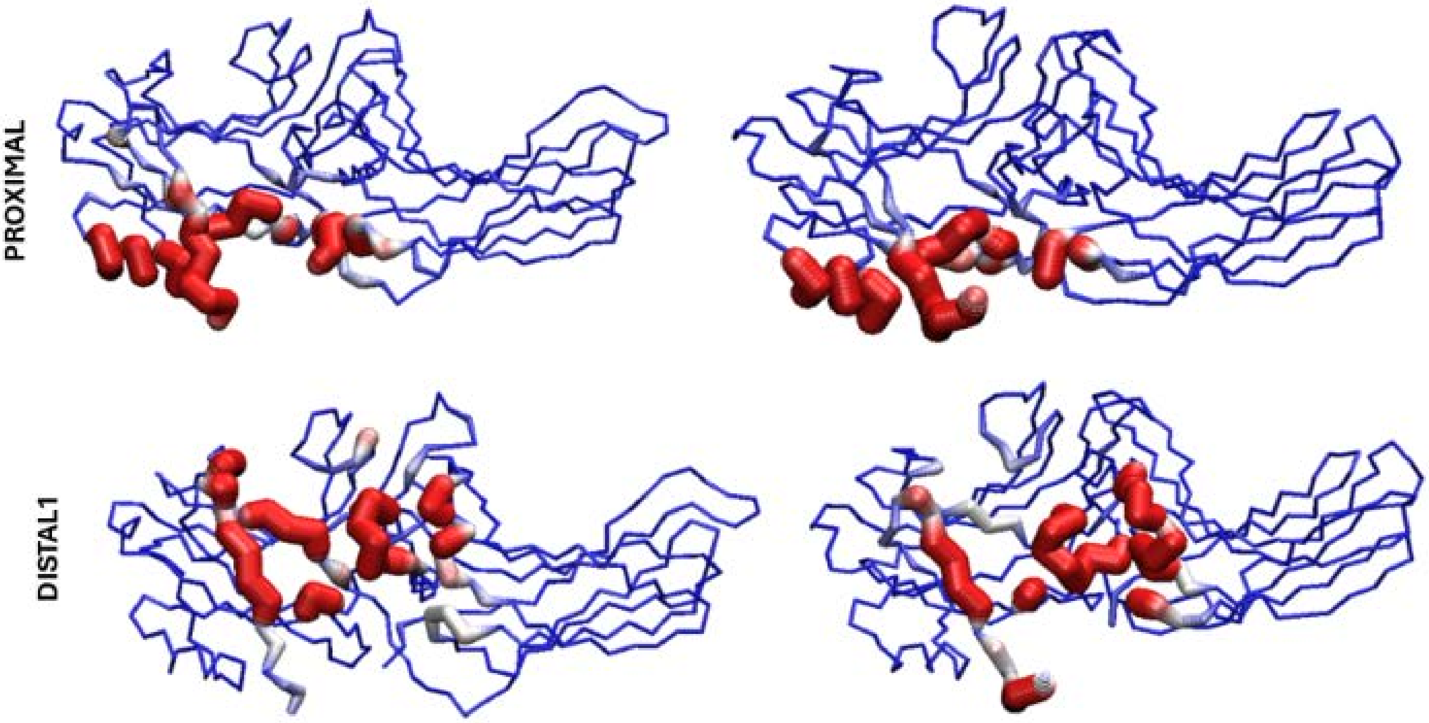


**Figure S18.** Contact numbers of the proximal made with surrounding regions that fall within 6 Å cutoff of the corresponding segment for in b-arr1$^{T224N}$ and b-arr2$^{T268I}$ in the membrane environment.

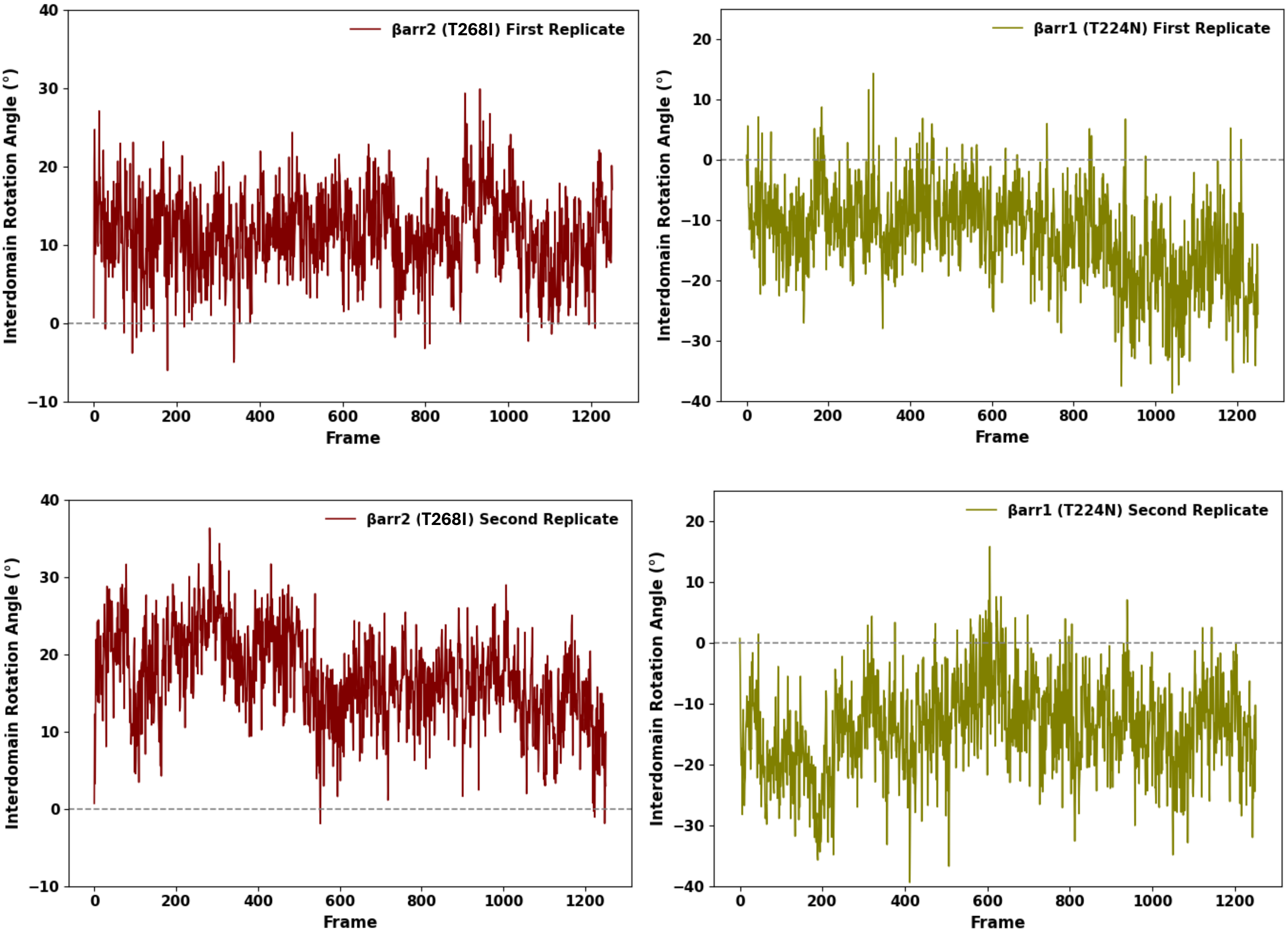

βarr2 (T268I) First Replicate
Interdomain Rotation Angle (°)
40
30
20
10
0
−10
0 200 400 600 800 1000 1200
Frame
βarr1 (T224N) First Replicate
Interdomain Rotation Angle (°)
20
10
0
−10
−20
−30
−40
0 200 400 600 800 1000 1200
Frame
βarr2 (T268I) Second Replicate
Interdomain Rotation Angle (°)
40
30
20
10
0
−10
0 200 400 600 800 1000 1200
Frame
βarr1 (T224N) Second Replicate
Interdomain Rotation Angle (°)
20
10
0
−10
−20
−30
−40
0 200 400 600 800 1000 1200
Frame

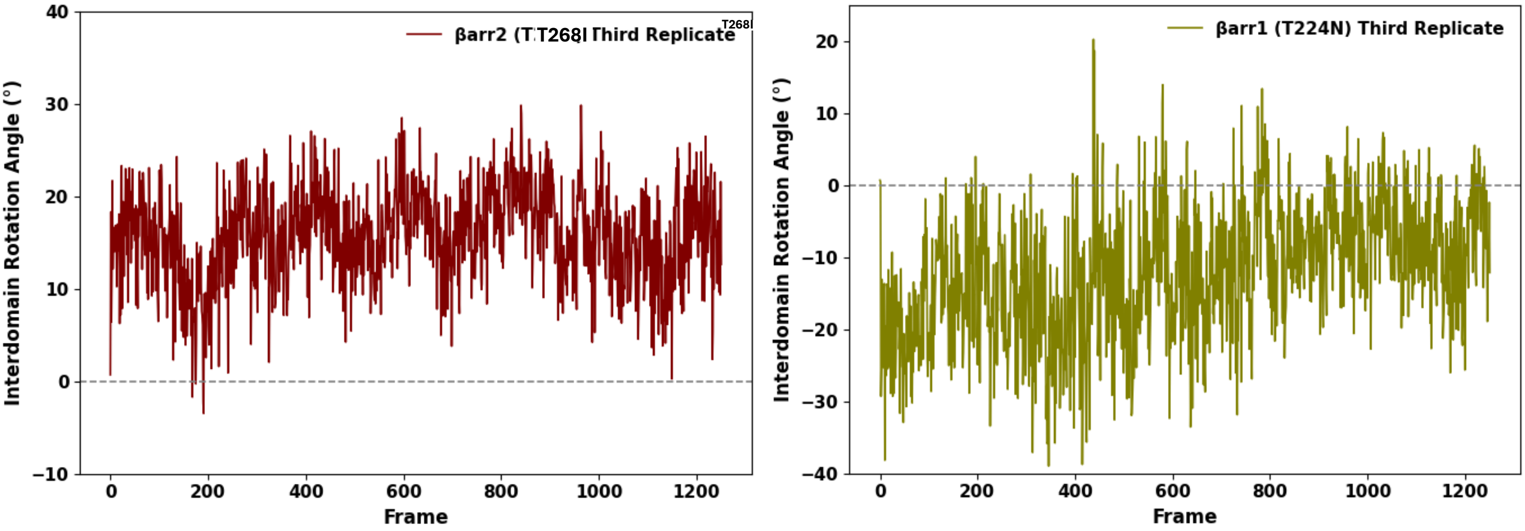


**Fig S19.** Time-line plots for interdomain rotation angles for β-arr1 and β-arr2 mutants at membrane
